# Characterization of a glycoside hydrolase that cleaves the rare GalNAcβ1→2(4,6-*O*-pyruvyl)Gal motif within a bacterial exopolysaccharide

**DOI:** 10.64898/2026.12.11.773234

**Authors:** Victor D. Kietzmann, Pascal Mrozek, G. Jacob Boehlich, Hanna Kristine Hallgren, Åsmund Kjendseth Røhr, Bjørge Westereng, Gustav Vaaje-Kolstad

## Abstract

Bacterial exopolysaccharides (EPS) are a diverse group of glycans that can serve a variety of functions in bacterial communities. Their utilization requires carbohydrate-active enzymes capable of depolymerizing the polymer by acting on its backbone to generate smaller products. Here, we report the characterization of two glycoside hydrolases from the Gram-negative bacterium *Luteolibacter* sp. VK1 that degrade a high-molecular-mass EPS from *Lactiplantibacillus pentosus* KW1 (EPS*_Lp_*) by an endo-type mechanism. The two enzymes, designated *Lvk1*GH123A and *Lvk1*GH123B, were assigned to the GH123 family based on sequence and structural analyses, with the latter identified as a distant homolog due to its low sequence similarity to known family members. While *Lvk1*GH123A showed only limited activity, size-exclusion chromatography revealed that *Lvk1*GH123B rapidly depolymerized EPS*_Lp_* into smaller oligosaccharides. Nuclear magnetic resonance spectroscopy and mass spectrometry further demonstrated that *Lvk1*GH123B, cleaved the internal GalNAcβ1→2(4,6-O-pyruvyl)Gal linkage in EPS*_Lp_*, a reaction that has not previously been reported. Substitution of putative active site residues Asp589 and Glu590 markedly reduced activity, supporting their respective roles as the auxiliary aspartate and catalytic glutamate, consistent with the proposed substrate-assisted catalytic mechanism of GH123 enzymes. Together, these findings expand the known catalytic repertoire of GH123 and highlight a previously unreported activity involved in bacterial EPS utilization.

## Introduction

Glycans constitute one of the most structurally diverse classes of biological macromolecules and perform a wide range of functions in all domains of life^1^. Their structural complexity arises from the large variety of constituent monosaccharides, linkage configurations, branching patterns, and non-carbohydrate modifications. Correspondingly, organisms have evolved an extensive repertoire of carbohydrate-active enzymes (CAZymes) responsible for the biosynthesis, modification, and degradation of these molecules^2^. Continued discovery of both novel glycans and CAZyme activities highlights the strong interdependence between glycan structural diversity and enzyme evolution.

Bacterial exopolysaccharides (EPS) are a particularly diverse group of glycans, which play important roles in microbial ecology, including protective functions, biofilm formation, and interspecies interactions^3–7^. EPS structures often contain unusual glycosidic linkages and modified monosaccharides and can differ considerably even among closely related strains^8–10^. One such polysaccharide is EPS*_Lp_*, which was recently isolated from *Lactiplantibacillus pentosus* KW1^8^. The repeating unit of EPS*_Lp_* contains four distinct glycosidic linkages and a pyruvylated galactose residue, making it an attractive substrate for the discovery of novel carbohydrate-active enzymes.

In a previous study, EPS*_Lp_* was used as substrate in enrichment cultures to isolate a Luteolibacter sp. capable of metabolizing EPS*_Lp_*^11^. Subsequent proteomics analysis identified two candidate proteins detected exclusively during growth on EPS*_Lp_*, VK1_493 and VK1_2703 (names derived from their locus IDs), as potential EPS*_Lp_*-degrading enzymes. Bioinformatic analysis assigned VK1_493 to glycoside hydrolase family 123 (GH123) based on sequence similarity, while VK1_2703 showed structural similarity to the same GH family, but could not be classified in the same family by sequence. Both candidates were hypothesized to act on the GalNAcβ1→2(4,6-O-pyruvyl)Gal linkage in EPS*_Lp_* but remained to be experimentally characterized.

GH123 enzymes are primarily known as exo-β-*N*-acetylgalactosaminidases acting on terminal β-linked *N*-acetylgalactosamine (GalNAc) residues, with activity demonstrated on 1→3 and 1→4 linkages as well as chromogenic substrates^12–17^. They are grouped into 6 subfamilies based on sequence similarity, and a previous study revealed that only a few have carbohydrate-binding modules (CBMs) appended to them^17^. Several members, e.g. NgaBa from *Cohnella abietis*, have been shown to possess oligosaccharide-releasing activity, together with an open, cleft-shaped active-site architecture commonly observed for endo-type enzymes^18^. This suggests that some GH123 members may be capable of binding and cleaving longer parts of the substrate chain, but cleavage within polymeric substrates is yet to be demonstrated.

Here we investigated the catalytic activities of VK1_493 and VK1_2703, hereafter designated *Lvk1*GH123A and -B, respectively, towards EPS*_Lp_*. We demonstrate that *Lvk1*GH123B efficiently depolymerizes EPS*_Lp_*, while *Lvk1*GH123A only shows detectable activity at high enzyme concentrations. By using size-exclusion chromatography (SEC) and mass spectrometry, we revealed that *Lvk1*GH123B cleaves EPS*_Lp_* internally in the chain into distinct oligosaccharides. Using NMR, we further show that *Lvk1*GH123B specifically hydrolyzes the GalNAcβ1→2(4,6-O-*R*-pyruvyl)Gal linkage within the EPS*_Lp_* polymer, a previously unreported activity. Structural modeling combined with site-directed mutagenesis further identified residues critical for catalysis and supports a conserved GH123 catalytic mechanism. These findings expand the known catalytic range of GH123 enzymes and provide new insights into the enzymatic degradation of structurally complex bacterial exopolysaccharides.

## Methods

### Production of GH123 constructs

Two proteins previously identified as candidate polysaccharide-degrading enzymes, *Lvk1*GH123A (gene locus ID: VK1_493) and *Lvk1*GH123B (gene locus ID: VK1_2703) from *Luteolibacter* sp. VK1, were selected for further characterization. Signal peptides were identified using SignalP 6.0^19^ through the web interface with default parameters as residues 1-29 and 1-19 for *Lvk1*GH123A and *Lvk1*GH123B, respectively. The genes encoding for mature *Lvk1*GH123A, residues 30-792, and *Lvk1*GH123B, residues 20-831, were codon-optimized for expression in *E. coli*, synthesized and cloned into pET28a(+) vectors using a commercial service (GenScript, China). The final products carried two additional *N*-terminal residues, MG, as well as a *C*-terminal His_6_ tag for expression and purification (Table S1).

### Site-directed mutagenesis

*Lvk1*GH123B variants were obtained using QuikChange site-directed mutagenesis using the *Lvk1*GH123B construct as template and primer pairs specific for each variant (Table S2). For truncation of the putative carbohydrate binding module (hereafter called *Lvk1*GH123B_ΔCBM_), primers were chosen to remove the CBM32-like domain (amino acids 20 – 185) and the linking region (amino acids 186 – 212) towards the catalytic domain, based on AlphaFold 3 prediction and FoldSeek analysis, without removing the α-helical interdomain-region predicted to be tightly packed to the catalytic domain (Table S1). PCR was performed at 25 µL scale according to manufacturer instructions using PfuUltra DNA polymerase (Agilent, USA) and the following conditions: 95 °C for 30 s; 18 cycles of 95 °C for 30 s, 55 °C for 60 s, 68 °C for 7.5 min; followed by 72 °C for 5 min. Parental plasmids were digested using *DpnI* restriction enzyme for 1 h at 37 °C. Products were transformed into *Escherichia coli* XL10-Gold Ultracompetent Cells (Agilent, USA) and cells were plated out on LB agar containing 50 µg/mL kanamycin and incubated overnight at 37 °C. Individual colonies were selected and grown overnight at 37 °C in LB medium containing 50 µg/mL kanamycin. Products were purified using a NucleoSpin Plasmid kit (Macherey-Nagel, Germany) and submitted with analytical primers to Eurofins Genomics (Germany) for Sanger sequencing.

### Enzyme expression and purification

Constructs were transformed into *Escherichia coli* BL21(DE3) for expression. 400 mL cultures were grown in 2 L flasks under shaking (200 rpm) in LB medium containing 50 µg/mL kanamycin at 37 °C to an OD of 0.6 to 0.8. Expression was induced using 0.1 mM Isopropyl β-D-1-thiogalactopyranoside (IPTG) and cultures were incubated for 20 h at 18 °C. Cells were harvested by centrifuging at 11,000 × *g* and 4 °C for 30 minutes, resuspended in 20 mL lysis buffer (20 mM Tris-HCl pH 7.5, 200 mM NaCl, 20 mM Imidazole) and lysed using an LM20 Microfluidizer (Microfluidics International Corporation, USA) at 15,000 psi. Lysates were clarified by centrifugation at 20,000 × *g* and 4 °C for 30 min and the supernatant applied to a 5 mL HisTrap HP column (Cytiva, USA) equilibrated in lysis buffer. The column was washed until the UV_280_ signal stabilized and proteins were eluted using a linear gradient from lysis buffer to elution buffer (20 mM Tris-HCl pH 7.5, 200 mM NaCl, 500 mM Imidazole) over 1 h at 5 mL/min. Fractions containing GH123 were identified by SDS-PAGE, pooled and concentrated using Amicon centrifugal filters (MWCO 10 kDa for *Lvk1*GH123B_ΔCBM,_ 30 kDa for all other variants) (Merck Millipore, Germany). Proteins were further buffer exchanged into 20 mM Tris pH 7.0, 100 mM NaCl using the same centrifugal filters. Purity of concentrated proteins was verified by SDS-PAGE and protein concentrations were determined by measuring absorbance at 280 nm using theoretical extinction coefficients of 145,300 M^-1^ cm^-1^ for *Lvk1*GH123B_ΔCBM_ and 188,980 M^-1^ cm^-1^ for all other variants, calculated with ProtParam (Swiss Institute of Bioinformatics, Switzerland) with a NanoDrop One (ThermoFisher Scientific, USA). Proteins were stored at around 50 µM concentration and 4 °C until further use.

### Initial activity assays

Reactions were performed in 20 mM Tris-HCl pH 7.0, 100 mM NaCl at 25 °C and under shaking (500 rpm) in a ThermoMixer (Eppendorf, Germany). Activities were tested at concentrations of 50 nM for *Lvk1*GH123B and 5 µM for *Lvk1*GH123A. 3 mg/mL exopolysaccharide from *Lactiplantibacillus pentosus* KW1 (EPS*_Lp_*) obtained as described previously^8^ was used as substrate. Reaction volumes were 2 mL, and 210 µL samples were taken at various timepoints, heated 5 minutes at 95 °C to inactive the enzyme, and stored at – 25 °C until analysis. A sample containing only EPS*_Lp_* and buffer was treated similarly and used as control. Reaction products were analyzed via matrix-assisted laser desorption ionization-time-of-flight mass spectrometry (MALDI-ToF MS) and size-exclusion chromatography (SEC), see below for details.

### Biochemical characterization

All reactions were performed at 25 °C under shaking (500 rpm) for 25 min in a ThermoMixer (Eppendorf, Germany) using 900 µL reaction volume and 50 nM *Lvk1*GH123B. Three independent reactions were performed in parallel for each condition. Samples (140 µL) were taken at 5 min intervals and the reaction stopped immediately by placing on a heating block set to 95 °C for 5 minutes. Following inactivation, samples were stored at -25 °C for later analysis and centrifuged at 11,000 × g for 5 minutes prior to further use (see sections below). For pH dependence analysis, reactions were performed using 3 mg/mL EPS*_Lp_* in 50 mM modified UB2 buffer^20^ (50 mM sodium acetate, 50 mM Bis-Tris, 50 mM Tris, 100 mM sodium chloride) adjusted to pH levels 5.0 to 8.5 using 37 % HCl . For NaCl dependence analysis, reactions were performed using 3 mg/mL EPS*_Lp_* in 50 mM Bis-Tris pH 6.0 and 0, 100, 200 or 300 mM. For substrate saturation assays, reactions were performed in 50 mM Bis-Tris pH 6.0 and 200 mM NaCl using EPS*_Lp_* concentrations of 12, 6, 3, 1.5, 0.75, 0.375, 0.1875 and 0.09375 mg/mL. Initial reaction rates were determined from the values obtained using the MBTH method (detailed below). Values for reducing-end concentrations were fitted linearly using the linear portion for each measurement condition, using 0 – 15, 0 – 20 or 0 – 25 min timepoints as appropriate (Figures S7–12). For active-site validation, the activity of *Lvk1*GH123B variants was assessed in 50 mM Bis-Tris pH 6.0, 200 mM NaCl at 25 °C using 3 mg/mL of EPS*_Lp_* and 1 µM of enzyme, with sampling at 24 and 72 h.

### Apparent Michaelis-Menten kinetics

Initial reaction rates and standard deviations from the substrate saturation assays were fitted using SciPy v1.18.1^21^ to the Michaelis-Menten equation by weighted nonlinear least-squares regression. Standard deviations were used as the fitting uncertainty. Parameter standard errors were obtained from the diagonal elements of the covariance matrix, and 95% confidence intervals of parameters were calculated using Student’s *t* distribution with six degrees of freedom. The apparent *k*_cat_ was calculated as V_max_/[E], using an enzyme concentration [E] of 50 nM. Due to the polymeric nature of EPS*_Lp_*, *K*_M_, *V*_max_ and *k*_cat_ values are reported as apparent kinetic parameters for reducing-end formation.

### Size-exclusion chromatography (SEC)

Size-exclusion chromatography was performed as described previously^11^. Samples obtained from the enzyme assays were prepared for SEC analysis by mixing 20 µL of sample with 80 µL of deionized water, heating at 95 °C for 5 minutes, centrifuging at 11,000 × g for 5 minutes and filtering through 0.22 µm filters. Analysis was performed at room temperature using a Yarra SEC-4000 and a Yarra SEC-2000 column (300 × 7.8 mm, 3 µm; Phenomenex, USA), coupled in series to a Dionex™ UltiMate™ 3000 HPLC system (Thermo Fisher Scientific, USA). The mobile phase consisted of 0.1 M Na_2_SO_4_, and the flow rate was set to 0.5 mL/min. Injection volumes were 20 µL. Detection was performed by tracking absorbance at 210 nm using a Dionex™ UltiMate™ 3000 VWD-3000 detector (Thermo Fisher Scientific, USA).

### Matrix-Assisted Laser Desorption/Ionization – Time-of-Flight Mass Spectrometry (MALDI-ToF MS)

MALDI-ToF MS was performed as described previously^11^. In brief, samples obtained from enzyme assays were diluted 1:10 in deionized water, heated at 95 °C for 5 minutes and centrifuged at 11,000 × g for 5 minutes. 1 µL of sample was spotted on a target plate with 2 µL of 9 mg/mL 2,5-dihydroxybenzoic acid/ACN (70/30, v/v) and dried under a stream of warm air. Samples were analyzed using a Bruker microFlex LRF instrument (Billerica, USA) using positive-ion mode. The mass range used for analysis was between 500 and 4000 Da.

### Quantification of reducing ends

Reducing sugar end concentration was determined according to the method described previously, with small modifications^22^. In brief, 50 µL of sample was mixed with 50 µL of 0.5 M NaOH and 50 µL of MBTH-A reagent containing 1.5 mg/mL 3-Methyl-2-benzothiazolinone-hydrazonehydrochloride (MBTH) and 0.5 mg/mL DTT. Samples were incubated for 15 minutes at 80 °C in a ThermoMixer (Eppendorf, Germany). After removal from the ThermoMixer (Eppendorf, Germany), samples were mixed with 100 µL of MBTH-B reagent containing 0.5% (w/v) FeNH_4_(SO_4_)_2_ * 12H_2_O, 0.5% (w/v) sulfamic acid (H_3_NSO_3_) and 0.5 M HCl, kept at room temperature for 60 minutes and filtered through a 0.45 µm pore size filter plate (Merck Millipore, Germany). 100 µL of filtered samples were transferred to a new microtiter plate and the absorbance at 620 nm recorded using a Varioskan LUX Multimode Microplate Reader (Thermo Scientific, USA). Each of the three independent reactions was assayed in duplicate. Standard curves were obtained similarly using a dilution series of *N*-acetylgalactosamine from 0.25 mg/mL in 1:2-steps and the identical sample buffer.

### Enzyme stability analysis

Thermal stability of *Lvk1*GH123B and its variants was determined using differential scanning fluorimetry (DSF). 25 µL samples containing 50 mM Bis-Tris (pH 6.0), 200 mM NaCl, 5x SYPRO Orange Protein Gel Stain (Merck, Germany) and 5 µM enzyme or mutant were analyzed using a CFX96 PCR cycler (Bio-Rad Laboratories, USA). Fluorescence was measured using the FRET channel from 10 °C to 95 °C, in 0.5 °C increments with a hold time of 10 s per step. Apparent melting temperatures (T_m_) were determined from the minima of the first derivative fluorescence curves using the CFX Maestro software (Bio-Rad Laboratories, USA). For curves displaying two melting transitions, the lower value was used for comparison between variants. Mean values and standard deviations were obtained from three independent measurements.

### NMR analysis

A sample representing the endpoint of EPS*_Lp_* cleavage was obtained by incubating 1 mL of 20 mg/mL EPS*_Lp_* in 50 mM Bis-Tris pH 6.0 and 200 mM NaCl with 1 µM *Lvk1*GH123B at 25 °C under shaking (500 rpm). After 48 h of incubation, an additional 1 µM *Lvk1*GH123B was added and incubation continued for 24 h. Following incubation, the reaction was stopped by heating at 95 °C for 5 min. The sample was lyophilized and then redissolved in 0.45 mL D_2_O containing 0.05 wt. % 3-(trimethylsilyl)propionic-2,2,3,3-*d*_4_ acid, sodium salt. The sample was measured using a 5 mm Norell® Sample Vault Series™ NMR tube. Spectra were recorded at 298 K unless otherwise noted using a Bruker AVANCE III HD 400 MHz instrument (Bruker BioSpin, Ettlingen, Germany) equipped with a BBO room-temperature probe. Chemical shifts are reported in ppm with Na-Trimethylsilylpropanoate-*d*_4_ (δ ^1^H/^13^C = 0.00 ppm) as internal standard. Coupling constants (*J*) are reported in Hz. ^13^C shift values were taken from DEPTQ. The following pulse programs were used: “zg30” for ^1^H, “deptqgpsp.2” for DEPTQ-^13^C, “cosygpmfppqf” for ^1^H-^1^H COSY, “dipsi2gpphzs” for ^1^H-^1^H-TOCSY, “hsqcetgpsisp2.2” for HSQC, “hsqcdietgpsisp.2” for HSQC-TOCSY, and “hmbcetgpl3nd” for HMBC. Chemical shifts for the reaction product are given in supplementary table S3 alongside the ^1^H-NMR and DEPTQ spectra.

### Sequence-similarity and conservation analysis

FASTA sequences of all GH123 family members were acquired by using the list of accession numbers obtained from the CAZy database and automatically retrieving the corresponding sequences from the NCBI Protein database on 02.10.2026. Catalytic domains were defined as the regions aligning to characterized GH123 family enzymes using the AlphaFold 3 models^23^ and FoldSeek structure similarity search^24^. Local BLASTP searches were performed against the full dataset containing 2266 protein sequences using NCBI BLAST+ (version 2.16.0)^25^ and the catalytic domains of *Lvk1*GH123A and *Lvk1*GH123B (residues 284-792 and 284-831), respectively. Searches were performed using BLOSUM62, SEG low-complexity filtering, an E-value threshold of 1 x 10^-3^, and one high-scoring segment pair per query-target pair. Only alignments covering a minimum of 70% of the catalytic-domain query were considered for the purpose of identifying the highest identity. For sequence conservation analysis, the dataset containing all GH123 amino acid sequences including *Lvk1*GH123B was clustered at 50% sequence identity using CD-HIT (version 4.8.1)^26,27^, retaining one representative per resulting cluster. Resulting sequences were aligned using MAFFT (version 7.526)^28^ and the region corresponding to D589 and E590 was identified using the aligned *Lvk1*GH123B sequence. Ten non-gap positions up- and downstream D589 and E590 were extracted, omitting columns representing insertions relative to *Lvk1*GH123B. The resulting alignment was visualized using WebLogo (version 3.9.1)^29^.

### Structural analysis

Structures of known GH123 family members were obtained from the Protein Data Bank (PDB). Structure models of *Lvk1*GH123A and *Lvk1*GH123B without bound substrate were obtained using the AlphaFold 3 server for single-chain predictions using default parameters and their amino acid sequence excluding signal peptides. Structures of *Lvk1*GH123B (mature form without signal peptide and affinity tag, 812 residues) in complex with EPS*_Lp_* oligosaccharides were predicted with AlphaFold 3 (v3.0.1)^23^. The multiple sequence alignment and structural templates were generated once with the default AlphaFold 3 data pipeline and reused for all predictions. Oligosaccharides of 4, 6, 8, 10 and 12 residues were built from the EPS*_Lp_* A repeat unit, →2)-β-D-Galp4,6(R-Pyr)-(1→3)-α-D-GlcpNAc-(1→4)-α-D-Galp-(1→3)-β-D-GalpNAc-(1→, in each of the four possible registers, that is, with each of the four residues at the reducing end. They were supplied as chains of Chemical Component Dictionary monomers (NGA, GLA, NDG and HLA) connected by explicit glycosidic bonds. As controls for ligand stereochemistry, the octasaccharide was also supplied as a single user-defined component, and oligosaccharides of 4, 8 and 12 residues as chains of user-defined tetrasaccharide repeat-unit components. Each of the 33 enzyme–ligand combinations were predicted with five seeds and five diffusion samples per seed (25 models), and four selected ligands were rerun with 20 seeds (100 models). Domains were assigned from the templates and from a Foldseek search^24^ of the ligand-free model against the Protein Data Bank. The catalytic residues were identified by mapping the active site of the *Bacteroides vulgatus* GH123 β-N-acetylgalactosaminidase in complex with GalNAc-thiazoline (PDB 5L7V) onto *Lvk1*GH123B through the template alignment. Models were superimposed on the ligand-free model by their Cα atoms, and protein–ligand contacts were defined by a heavy-atom distance below 4 Å. A pose was considered catalytically competent when the glycosidic oxygen of a β-GalNAc residue was within 4 Å of the E590 carboxylate and its N2 atom within 4 Å of the D589 carboxylate. Such poses were clustered by single linkage at a ligand heavy-atom RMSD of 3 Å, and the cluster medoid was taken as the representative complex. Because AlphaFold 3 can invert stereocentres in carbohydrates, all ligand stereocentres were re-assigned from the predicted coordinates with RDKit and compared with the reference structure. Figures were prepared with PyMOL (version 3.1.8)^30^.

## Results

### VK1_2703 is a distant homolog of the GH123 family

An earlier study detected the proteins encoded by VK1_493 and VK1_2703 specifically when *Luteolibacter sp*. VK1 was grown on EPS*_Lp_* as main carbon source^11^. In that study, protein sequence annotation identified VK1_493 as a family GH123 member, whereas VK1_2703 only resembled the latter family by structure. In the present study, pairwise sequence alignments of the catalytic domains of VK1_493 and VK1_2703 against other CAZy-classified GH123 family members revealed maximum sequence identities of 27.3% and 20.2%, respectively, with a minimum alignment coverage of 70% (Supplementary files S1 to S4). Despite its low sequence identity to characterized GH123 enzymes, the predicted structure of VK1_2703 shares their overall fold and secondary-structure topology (Fig. 2A, B), supporting its classification as a distant GH123 homolog. The proteins encoded by the VK1_493 and VK1_2703 genes were thus named *Lvk1*GH123A and -B, respectively, following established conventions for glycoside hydrolase nomenclature^31^.

**Figure 1.**
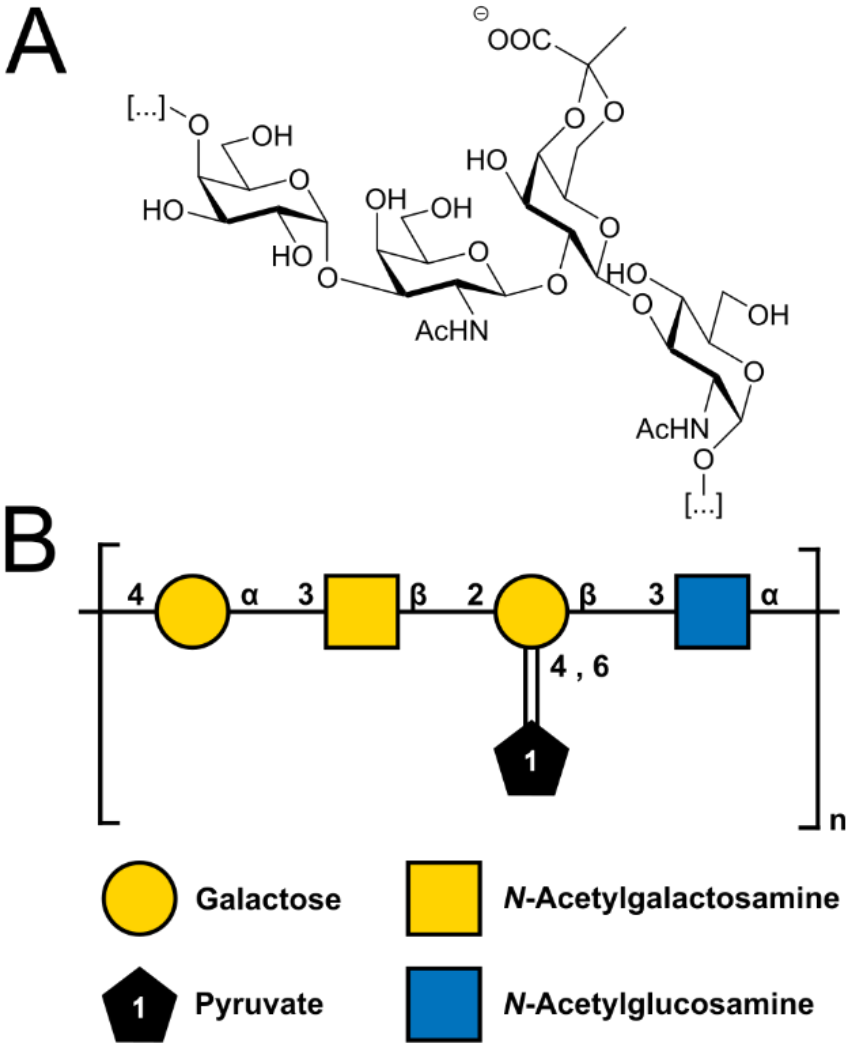
Structure of the exopolysaccharide from *Lactiplantibacillus pentosus* KW1 (EPS*_Lp_*)^8^. The structure is shown in its skeletal formula (A) and schematically using the symbol nomenclature for glycans (SNFG) (B).

**Figure 2.**
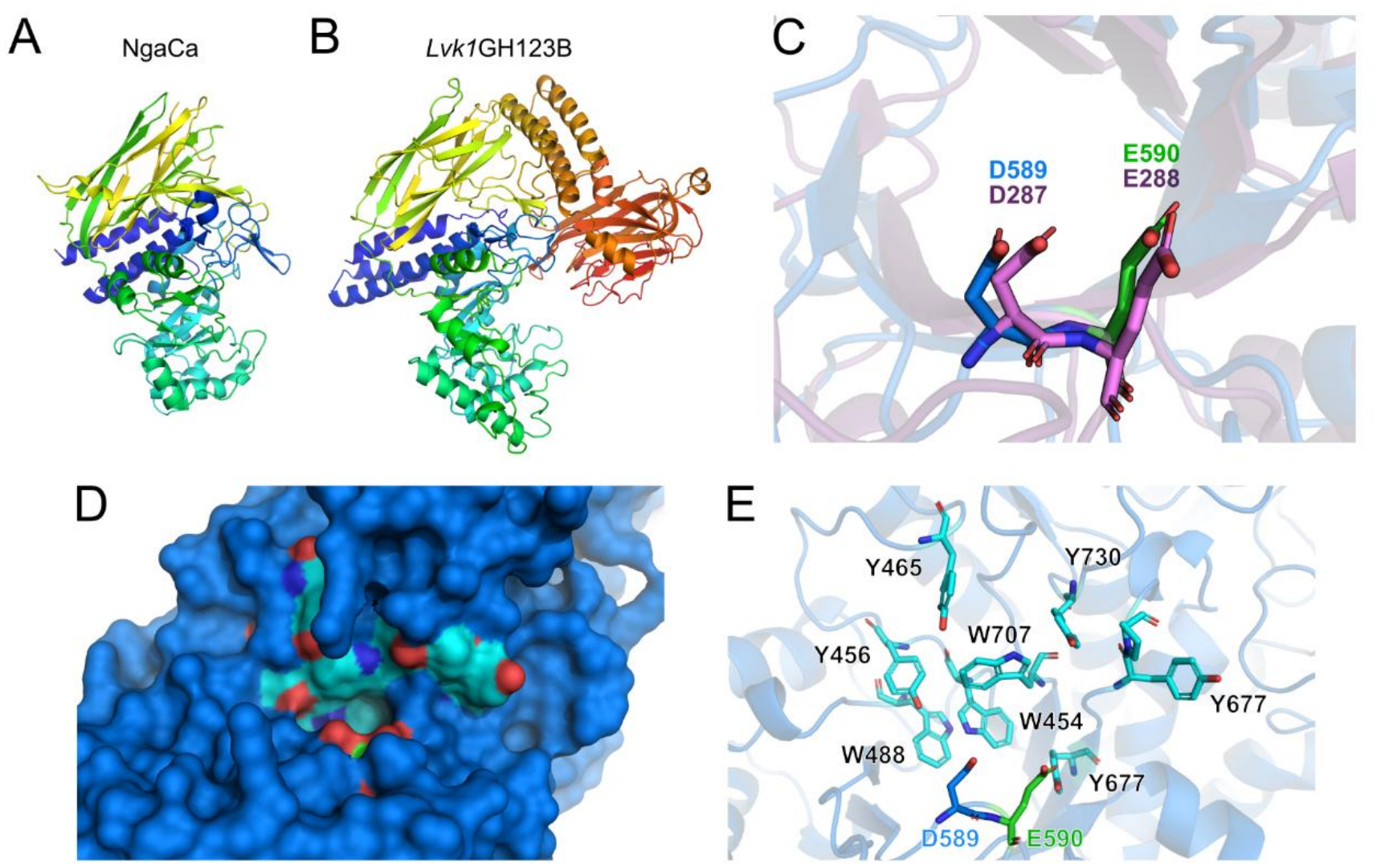
Structural analysis of *Lvk1*GH123B. A) NgaCa from *Cohnella abietis*, PDB 8K2F, and B) *Lvk1*GH123B, AlphaFold 3 model, illustrated as cartoon representations. C) Superposition of NgaCa (Purple) and *Lvk1*GH123B (Green/Blue). The putative catalytic residues are shown as stick representations. D) Surface representation and E) Cartoon representation of putative *Lvk1*GH123B active site. Aromatic residues lining the putative substrate binding site are colored in turquoise. Putative catalytic residues are shown in green (E590) and blue (D589).

Canonical GH123 enzymes are proposed to use substrate-assisted catalysis in which the C2 acetamido group of the substrate participates in the formation of an oxazolinium ion reaction intermediate. They possess a catalytic glutamate, that acts as an acid and base, and a neighboring carboxylate residue which is thought to stabilize the transition state^14^. To identify the relevant residues in the distant homolog *Lvk1*GH123B, we superimposed the *Lvk1*GH123B catalytic domain with an experimentally characterized GH123, NgaCa, and found that D589 and E590 align well with its known catalytic residues, D287 and E288, respectively (Fig. 2C), suggesting their involvement in the potential catalysis of EPS*_Lp_* depolymerization. Analysis of the sequence region around D589 and E590 using a redundancy-reduced set of GH123 family members show a high degree of conservation of these residues (Fig. S1). To further investigate the putative active site of *Lvk1*GH123B, we analyzed the general architecture around the putative catalytic residue, E590, and found that the *Lvk1*GH123B substrate-binding site is predicted to be cleft-shaped and relatively open (Fig. 2D). Its surface is lined with several aromatic residues, suggesting their potential involvement in substrate recognition (Fig 2E). GH enzymes, including characterized GH123 members, often contain aromatic residues in and around their active site that contribute to substrate recognition through CH/π interactions^32–34^. However, superpositions with the *Lvk1*GH123B model did not reveal additional, strongly conserved residues beyond D589 and E590.

### Structural comparison of *Lvk1*GH123A and *Lvk1*GH123B

To gain insight into potential substrate binding and the catalytic mechanisms of *Lvk1*GH123A and -B, AlphaFold-predicted structural models of both enzymes were compared, focusing on features potentially involved in substrate recognition and catalysis. (Fig. 3A). Both models show an N-terminal CBM32-like domain, which is connected to a C-terminal GH123-like catalytic domain through an α-helical interdomain region. The catalytic domain displays the characteristic GH123 architecture, including a β-sandwich sub-domain, a (β/α)_8_-barrel-like catalytic region, and a C-terminal α-helical subdomain. Both catalytic domains, including the active sites, were mostly modeled with high local confidence (pLDDT > 90; Fig. S2). However, confidence was lower for the CBM32-like-domains and interdomain-regions (pLDDT > 70; Fig. S2) and was particularly low for the CBM32 loops predicted to be facing towards the active site (pLDDT < 70; Fig. S2). While both enzymes appear relatively similar in overall structural architecture, the analysis revealed clear differences in active-site topography as *Lvk1*GH123B is predicted to possess a relatively open, cleft-shaped active site, while the active site of *Lvk1*GH123A appears more enclosed (Fig. 3B). Structural comparison with other GH123 enzymes revealed that the cleft-shaped active site of Lvk1GH123B more closely resembles that of the oligosaccharide-releasing NgaCa^18^, than the pocket-like active site of the classical exo-acting CpNga123^13^ (Fig. S3).

**Figure 3.**
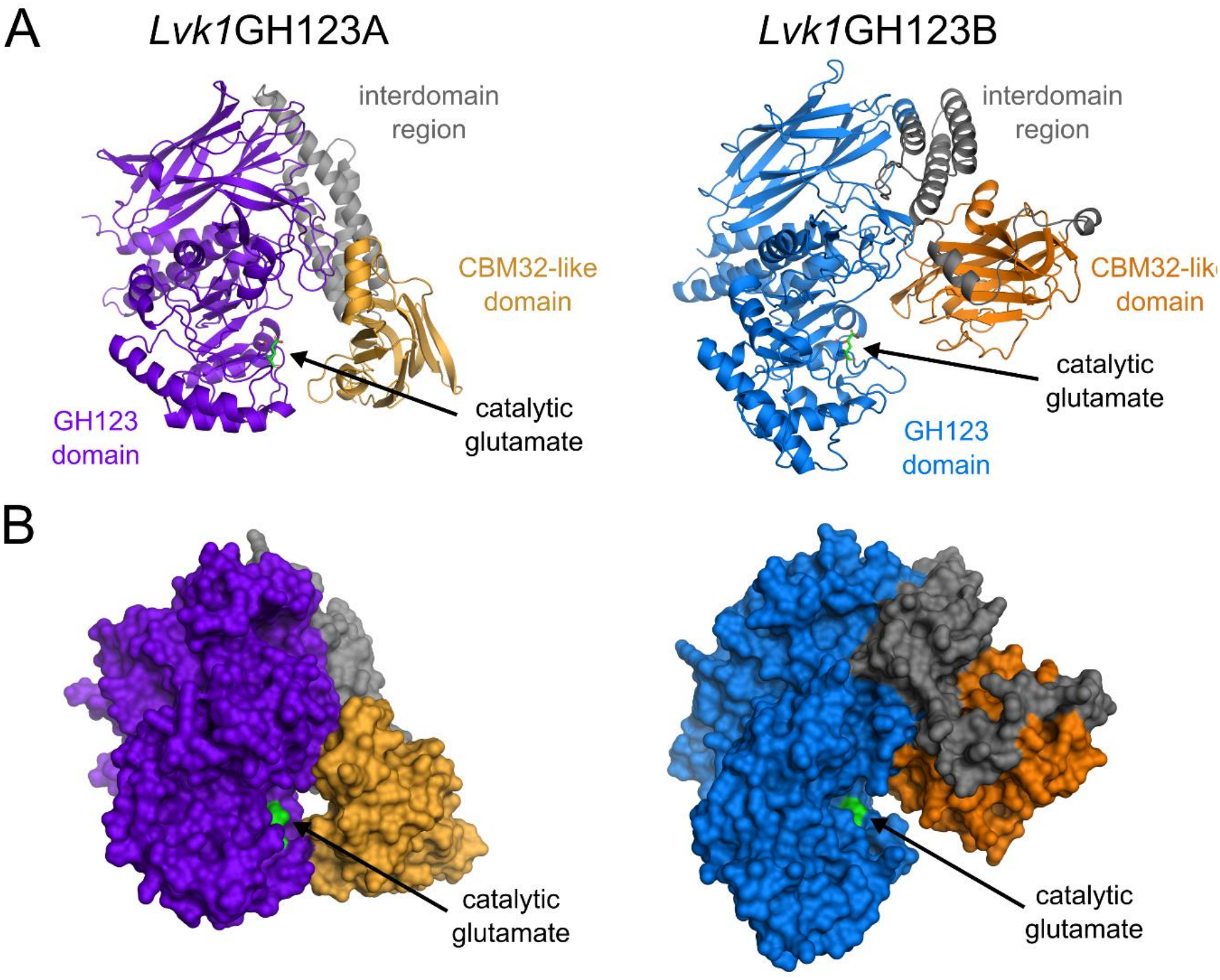
Structural comparison of *Lvk1*GH123A and *Lvk1*GH123B. A) *Lvk1*GH123A and *Lvk1*GH123B illustrated in cartoon representation showing the CBM32-like domain (yellow, residues 30-187 and orange, residues 20-185), α-helical interdomain region (gray, residues 188-283 and residues 186-283) and catalytic domain (purple, residues 284-792 and blue, residues 284-831), respectively. The amino acid predicted to represent the catalytic glutamate (E562, left and E590, right) is shown as green colored sticks. B) *Lvk1*GH123A and *Lvk1*GH123B shown in surface representation, using the same coloring scheme as for panel A. The protein structures were visualized using PyMOL v3.1.8^30^.

### Expression and purification of *Lvk1*GH123A and *Lvk1*GH123B

*Lvk1*GH123A and *Lvk1*GH123B were expressed recombinantly without their predicted N-terminal signal peptides in *E. coli* BL21 using pET-28a(+) vectors and purified by immobilized metal affinity chromatography using a C-terminal His_6_ tag. SDS-PAGE analysis shows that both proteins were >95% pure (Fig. S4). Approximately 82.6 mg and 5.7 mg of pure protein were obtained per liter of culture for *Lvk1*GH123A and *Lvk1*GH123B, respectively.

### *Lvk1*GH123B catalyzes endo-type depolymerization of EPS*_Lp_*

To assess activity of the enzymes towards EPS*_Lp_*, product formation in reaction mixtures containing *Lvk1*GH123A and -B, and the polysaccharide, was monitored over time using size-exclusion chromatography (SEC; Fig. 4). The reaction containing 5 µM *Lvk1*GH123A only showed a minor shift in the peak representing the polymeric substrate toward longer retention times (i.e. smaller products) after 72 hours incubation (Fig. 4A). In contrast, *Lvk1*GH123B depolymerized most of the high-molecular-mass EPS*_Lp_* within two hours incubation with 100-fold less enzyme (Fig. 4B).

**Figure 4.**
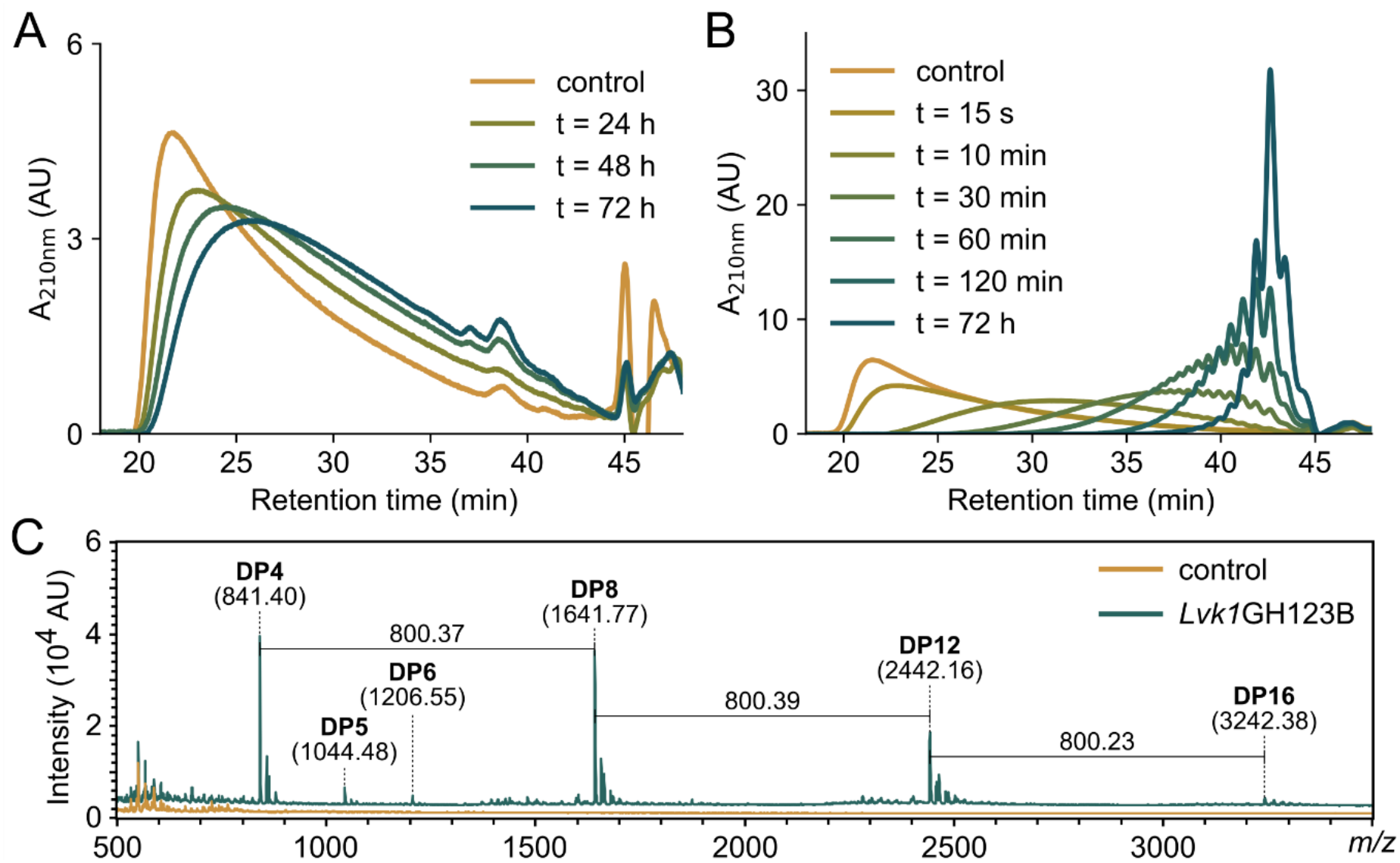
Depolymerization of EPS*_Lp_* by *Lvk1*GH123A and -B. A) Size-exclusion chromatographic traces of reactions containing 3.0 mg/mL EPS*_Lp_* incubated with 5.0 µM *Lvk1*GH123A (A) or 50 nM *Lvk1*GH123B (B), obtained at different time points. Traces indicate absorbance at 210 nm. C) MALDI-ToF analysis of reaction products generated by incubating 50 nM *Lvk1*GH123B for 120 minutes with 3.0 mg/mL EPS*_Lp_*. Expected *m/z* values for DP5 (DP4 + HexNAc) and DP6 (DP4 + HexNAc + Hex) are 1044.35 and 1206.40 respectively. All adducts represent [M + Na]^+^. Hex: Hexose; HexNAc: *N*-acetylhexosamine.

MALDI-ToF analysis of reaction products generated by *Lvk1*GH123B revealed high intensity peaks corresponding to sodium adducts of oligosaccharides comprising one to four EPS*_Lp_* tetrasaccharide repeating units (Fig. 4C; assigned DP4, DP8, DP12 and DP16). Peaks representing DP5 and DP6 oligosaccharides were also observed, but at substantially lower intensity. Given the pronounced activity of *Lvk1*GH123B towards EPS*_Lp_* and the negligible depolymerization observed with *Lvk1*GH123A, even at a 100-fold higher enzyme concentration, subsequent analyses focused exclusively on *Lvk1*GH123B.

### *Lvk1*GH123B hydrolyzes the GalNAcβ1→2(4,6-O-pyruvyl)Gal linkage in EPS_Lp_

The 72 h digest of EPS*_Lp_* with *Lvk1*GH123B (Fig. 4B) was used to identify the cleaved glycosidic linkage by NMR spectroscopy. The NMR analysis revealed the predominant product as an EPS*_Lp_*-derived tetrasaccharide. The reducing end sugar of this oligosaccharide was identified as the 3-substituted GalNAc whereas the non-reducing end sugar was identified as 4,6-O-pyruvylated β-Gal (Fig. 5, Table S3 and Fig. S5–6). These results demonstrate that *Lvk1*GH123B selectively hydrolyzes the GalNAcβ1→2(4,6-O-pyruvyl)Gal linkage in EPS*_Lp_*. No signals corresponding to internal GalNAc or 4,6-O-pyruvylated β-Gal were detected, indicating a near-complete conversion of the EPS*_Lp_* into the tetrasaccharide species (Fig. 5).

**Figure 5.**
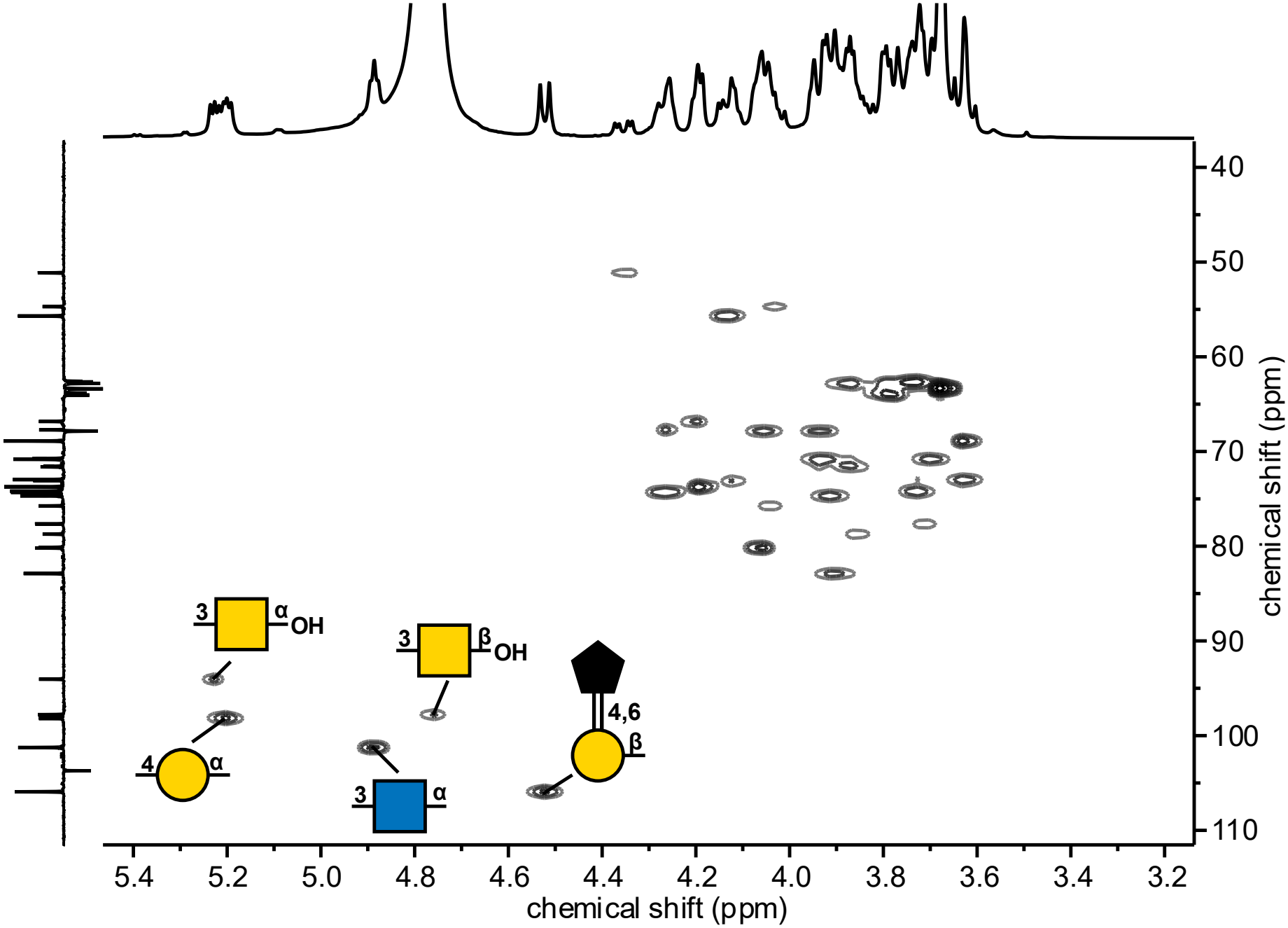
NMR analysis of EPS*_Lp_* hydrolyzed by *Lvk1*GH123B. Oligosaccharide products were generated by two consecutive incubations of EPS*_Lp_* (20 mg/mL) with *Lvk1*GH123B (1 µM initially and a further 1 µM after 48 h). The HSQC spectrum shows the reaction products after a total incubation time of 72 h. Monosaccharide assignments are indicated using Symbol Nomenclature for Glycans (SNFG).

### Effects of pH, NaCl concentration and substrate concentration on *Lvk1*GH123B activity

The effects of pH and NaCl concentration on enzyme activity were assessed by measuring initial reaction rates based on the formation of reducing ends. *Lvk1*GH123B showed activity at a relatively broad pH range and retained more than 80% of maximal activity between pH 5.5 and 7.0, with the highest activity observed at pH 6.0 (Fig. 6A). Variations in NaCl concentrations revealed a maximum activity at 200 mM, although activity was largely maintained across the tested concentrations (Fig. 6B). Having established suitable assay conditions, the apparent kinetic parameters of *Lvk1*GH123B were determined at pH 6.0 and 200 mM NaCl by measuring initial rates of reducing-end formation at varying EPS*_Lp_* concentrations (Fig. 6C). Reaction rates increased with substrate concentration and approached saturation within the tested concentration range. Weighted nonlinear regression using the Michaelis–Menten equation yielded an apparent *K*_M_ of 0.58 ± 0.05 mg/mL, a *V*_max_ of 115.3 ± 5.0 nM s⁻¹, and an apparent *k*_cat_ of 2.31 ± 0.10 s⁻¹ (values are reported with 95% confidence intervals). As substrate concentrations were expressed on a mass basis, these parameters describe the apparent kinetics of reducing-end formation during EPS*_Lp_* depolymerization.

**Figure 6.**
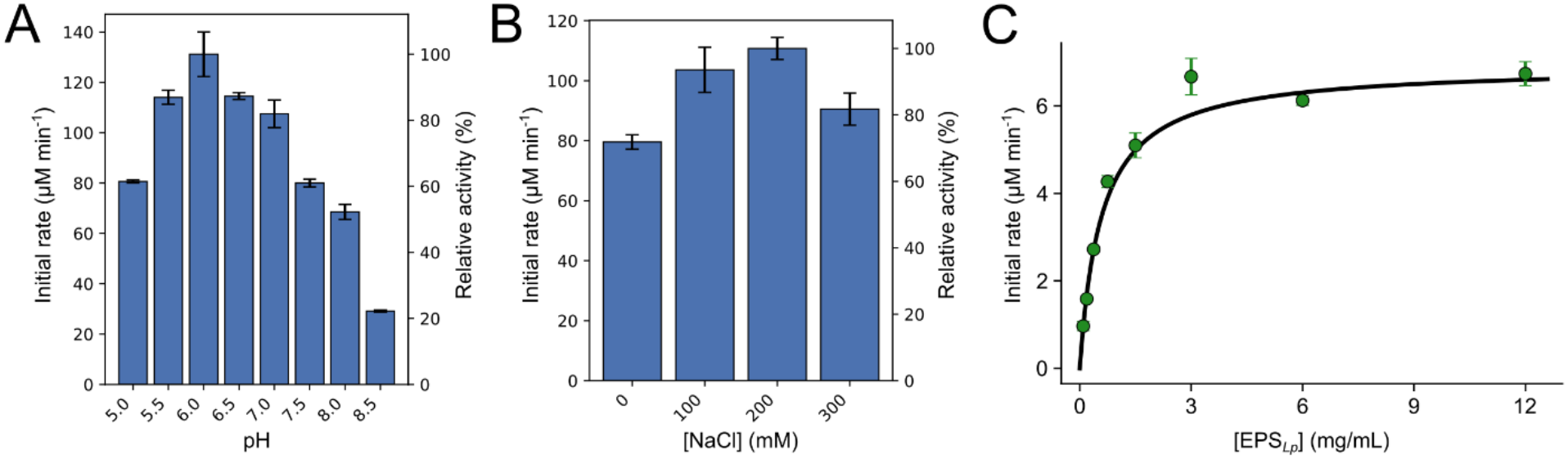
Biochemical properties of *Lvk1*GH123B. A) Initial reaction rates determined in modified universal buffer 2 (50 mM sodium acetate, 50 mM Bis-Tris, 50 mM Tris, 100 mM sodium chloride) with varying pH and B) in 50 mM Bis-Tris at pH 6.0 and different concentrations of sodium chloride, using 3 mg/mL of EPS*_Lp_*. C) Initial reaction rates in 50 mM Bis-Tris pH 6.0, 200 mM NaCl using concentrations of EPS*_Lp_*, ranging from 0.094 to 12 mg/mL. Reactions were sampled in 5-minute intervals from 0 to 25 minutes. The solid line represents the fit of the Michaelis–Menten equation to the experimental data by nonlinear regression. Initial reaction rated were calculated from reducing-end concentrations determined using the MBTH-method. All reactions were conducted at 25 °C using 50 nM *Lvk1*GH123B. Each independent reaction was measured in two technical replicates. All data points and error bars represent means ± standard deviations from three independent reactions. Kinetic parameters are estimates ± 95% confidence intervals. Fits are available in Figures S7–12, raw data under *Repository*.

### Predicted substrate-binding architecture of *Lvk1*GH123B

Similarly to the characterized GH123 enzyme AmGH123^17^, *Lvk1*GH123B carries an N-terminal CBM32-like domain. In *Lvk1*GH123B, parts of the CBM32 are positioned close to the aromatic residues lining the active site of the catalytic domain (Fig. 2D, E). To investigate and conceptualize substrate binding by *Lvk1*GH123B and to probe the potential involvement of this domain in substrate binding, and specifically the pyruvylated galactose residue, we employed AlphaFold 3 complex prediction to obtain a model of *Lvk1*GH123B with an EPS*_Lp_*-derived tetrasaccharide docked in the active site (Fig. 7). Predictions were made for oligosaccharides of 4 to 12 residues, giving 1125 models in total. In 112 of these (10%) a β-GalNAc was placed in a catalytically competent position, and 93 of the 112 shared the same GalNAc position. For the tetrasaccharide this was the case for 18 of 350 models, and one of these, without stereochemical errors in the ligand, is shown in Figure 7. The model shows that the tetrasaccharide is placed along the aromatic residues of the cleft-shaped active site, suggesting their involvement in substrate recognition and positioning. The scissile bond of the EPS*_Lp_*-tetrasaccharide is positioned in close proximity to the putative catalytic and auxiliary residues, E590 and D589. Additionally, the model shows that two amino acids with basic side chains of the CBM32-like domain, R173 and K174, lie 4.6 and 2.9 Å from the pyruvyl substituent, respectively. Only K174 meets the 4 Å contact criterion in this model and may form a salt bridge with the substrate.

**Figure 7.**
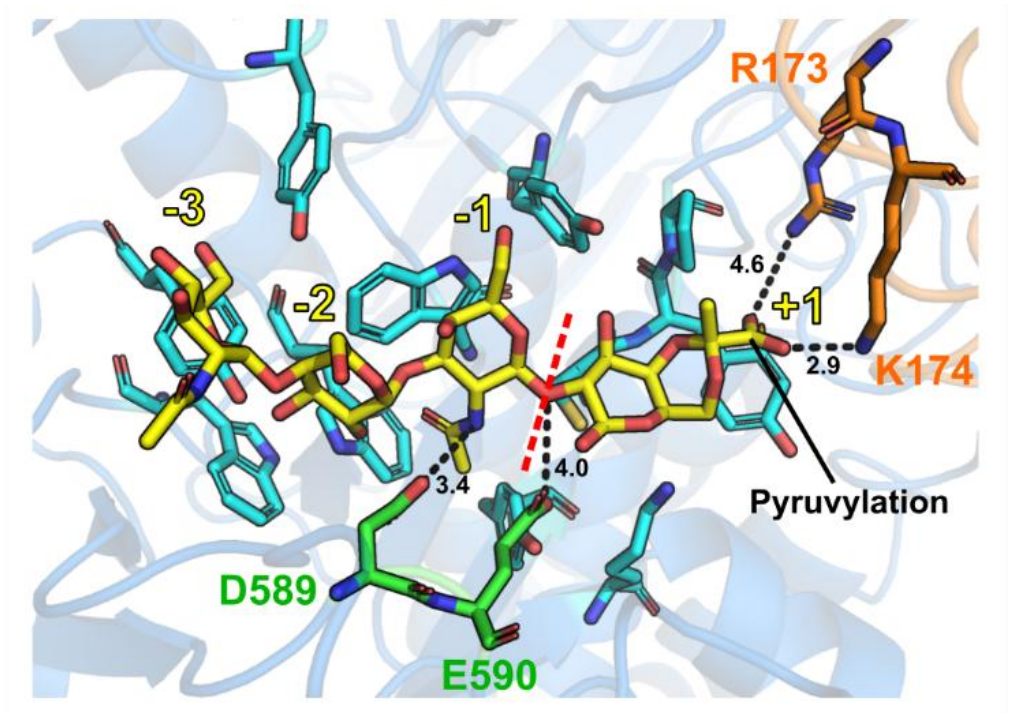
Analysis of the *Lvk1*GH123B active site. Close-up of *Lvk1*GH123B model active site in complex with EPS*_Lp_*-derived tetrasaccharide. Substrate position represents binding predicted by AlphaFold 3. The red line indicates the scissile bond. Distances are in Å. Cyan/Green: Residues part of the catalytic domain. Orange: Residues part of the CBM32 domain.

### Validation of catalytic residues by mutagenesis

Based on structural analysis suggesting that D589 and E590 are involved in catalysis and that the CBM32 domain contributes to the substrate-binding cleft, these residues and the role of the CBM32 domain were selected for experimental validation through mutagenesis. To investigate the roles of the putative catalytic acid/base E590 and the reaction intermediate-stabilizing residue D589, three *Lvk1*GH123B variants were generated by site-directed mutagenesis, carrying the substitutions D589N, E590Q, or both (Table S1). A truncated variant (amino acids 213-831), lacking the CBM32-like domain and the part of the interdomain region wrapping around it, was also produced, to investigate its potential involvement in catalytic activity and enzyme stability. All variants were produced successfully, and the purified expression products showed a single dominant band near the expected molecular mass on SDS-PAGE (Fig. 8A). Differential scanning fluorimetry (DSF) analysis revealed that the D589N, E590Q, and double-mutant variants of *Lvk1*GH123B exhibited apparent melting temperatures (*T*_m_) that were 1.0, 4.0, and 5.5 °C lower compared to the wild-type enzyme, respectively (Fig. 8B, see Fig. S5 for the corresponding DSF melting curves). The variants D589N and E590Q displayed a biphasic thermal transition, and the reported melting temperatures correspond to the lower transition peak (Fig. S13). In contrast, *Lvk1*GH123B_ΔCBM_ exhibited the largest decrease in apparent melting temperature, with a *T*_m_ approximately 14 °C lower than that of the wild-type enzyme (Fig. 8B).

**Figure 8.**
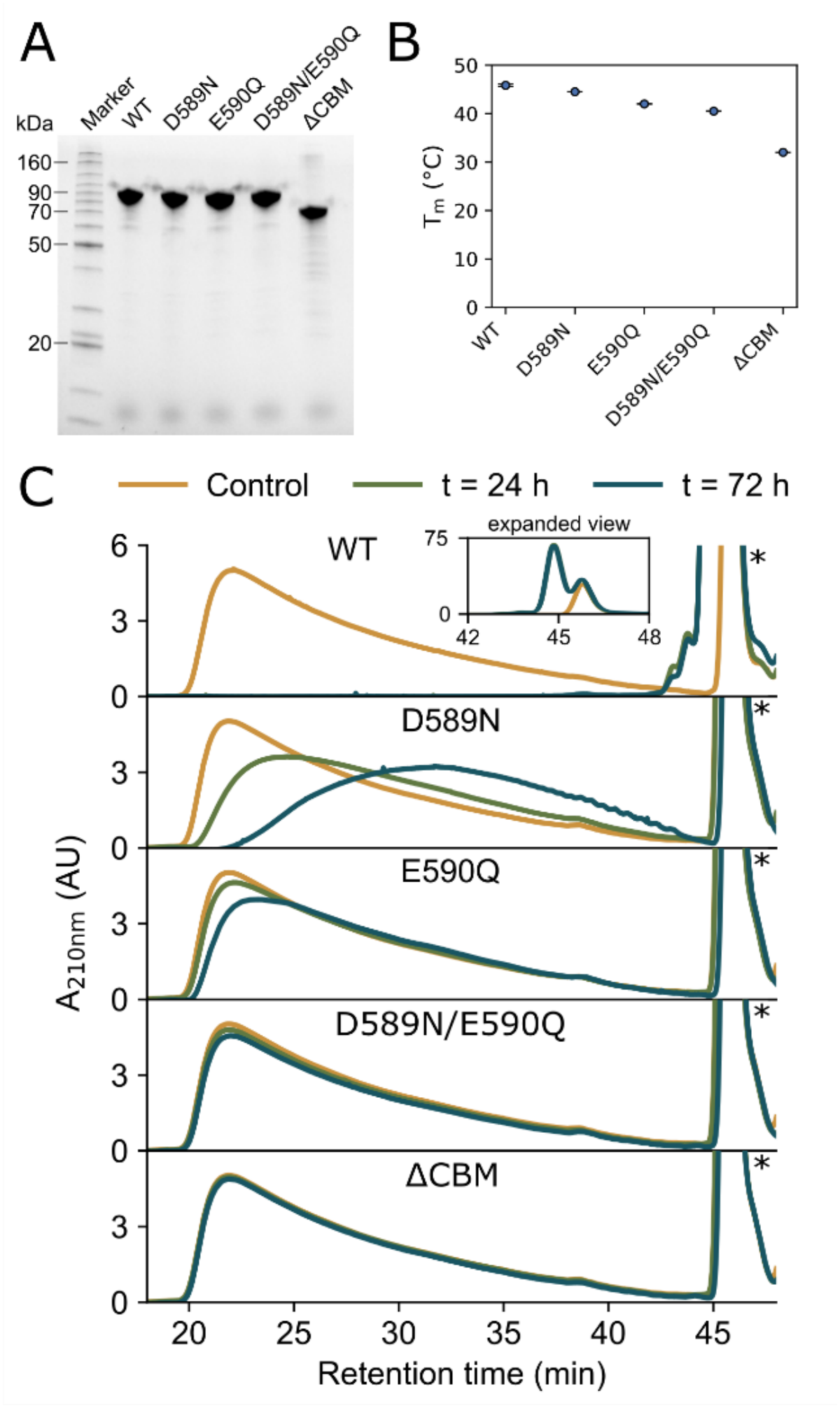
Biochemical characterization of *Lvk1*GH123B variants. A) SDS-PAGE of purified wild-type *Lvk1*GH123B and its variants. B) Apparent melting points (*T*_m_) of enzyme variants obtained by differential scanning fluorimetry (DSF) analysis. Values represent mean ± standard deviations from three technical replicates. DSF melting curves are shown in Fig. S5 and the lower transition is reported for D589N and E590Q variants. C) Analysis of enzyme activity of *Lvk1*GH123B variants towards EPS*_Lp_* by SEC. All reactions contained 3 mg/mL EPS*_Lp_* and 1 µM enzyme incubated in 50 mM Bis-Tris pH 6.0, 200 mM NaCl at 25 °C up to 72 h. Asterisk (*) indicates signal derived from buffer salts. Inlet shows expanded view of the main product peak for the *Lvk1*GH123B WT.

To determine enzyme activity, the *Lvk1*GH123B variants were incubated with EPS*_Lp_* at 25 °C. SEC analysis of the reaction products revealed a substantial decrease in EPS*_Lp_* depolymerization for all variants, with D589N/E590Q and *Lvk1*GH123B_ΔCBM_ showing no detectable activity (Fig. 8C). The catalytic acid/base substitution variant E590Q only showed minor signs of activity, indicated by a marginal shift of the polymeric peak towards lower molar mass products after 72 h incubation. The D589N variant retained more activity than the E590Q variant, indicated by the substantial broadening of the polymer peak after 72 h incubation. However, this profile obtained using 1 µM D589N is very similar to that of 50 nM *Lvk1*GH123B WT at 10 minutes (Fig. S14), which indicates a substantial reduction in catalytic activity under the conditions tested. Together, these observations support the assignments of E590 as the general catalytic acid/base and D589 as an auxiliary negatively charged amino acid required for efficient catalysis, most likely by stabilization of a reaction intermediate. Furthermore, although the present data do not distinguish contributions to substrate binding from effects on protein stability, the inactivity of *Lvk1*GH123B_ΔCBM_ indicates that the N-terminal domain is required for enzyme function.

## Discussion

Bacterial exopolysaccharides (EPS) exhibit considerable structural diversity, yet the enzymes responsible for their degradation remain poorly characterized. One example is EPS*_Lp_* from *L. pentosus* KW1, which has a characterized tetrasaccharide repeating unit^8^ but for which no enzymes have previously been reported that cleave its glycosidic linkages or remove the pyruvyl modification of its galactose residue. Our previous enzyme discovery study identified several candidates potentially involved in the degradation of EPS*_Lp_*^11^. Here, we demonstrate that one of these enzymes, designated *Lvk1*GH123B, is an endo-acting glycoside hydrolase that depolymerizes EPS*_Lp_* by selectively cleaving the GalNAcβ1→2(4,6-*O*-(R)-pyruvyl)Gal linkage.

GH123 enzymes characterized so far are predominantly exo-β-*N*-acetylgalactosaminidases acting on the terminal GalNAc, although a recent study demonstrated oligosaccharide-releasing capability in some family members^18^. The endo-type cleavage of a high-molar-mass EPS demonstrated here expands the known functional repertoire of the GH123 family. Also, to our knowledge, *Lvk1*GH123B is the first enzyme reported to hydrolyze the GalNAcβ1→2(4,6-*O*-R-pyruvyl)Gal linkage. The endo-acting activity of *Lvk1*GH123B is consistent with its predicted secretion by *Luteolibacter* sp. VK1, allowing extracellular depolymerization of EPS*_Lp_* into shorter oligosaccharides that can be further degraded by other CAZymes, either extracellularly or following uptake into the periplasm or cytoplasm. Extracellular processing is supported by the findings of Kietzmann et al. (2026), where we detected oligosaccharides shorter than the tetrasaccharide repeating unit, including de-pyruvylated species, in culture supernatants. These observations suggest that at least some of the downstream oligosaccharide processing occurs outside the cell, although cell lysis could also contribute to the supernatant profile.

The predicted *Lvk1*GH123B structure displays an overall architecture similar to that of characterized GH123 enzymes, including the neighboring Glu and Asp residues in the active site, which are proposed to be responsible for the substrate-assisted catalysis. In the predicted *Lvk1*GH123B-substrate complex, D589 and E590 were positioned close to the experimentally verified β1→2 linkage, with multiple aromatic amino acids lining the putative binding site. Superposition with NgaCa and the mutational data support the assignment of E590 as the catalytic acid/base and D589 as the auxiliary aspartate. However, the active-site topology differs markedly from the deep pockets found in classical exo-active GH123 enzymes. Instead, *Lvk1*GH123B possesses an open cleft active site, which may allow accommodation of the polymeric substrate with several sugar residues on both sides of the scissile bond, providing a plausible structural basis for the observed endo-activity.

Meanwhile, the precise role of the CBM32-domain of *Lvk1*GH123B remains much less resolved. A previous study investigating the prevalence of CBMs appended to GH123 enzymes found that while CBMs are rarely associated with GH123 enzymes, CBM32 was most common among the few identified examples^17^. Generally, CBM32 domains have been found to bind a variety of Gal, GlcNAc and GalNAc-containing substrates, including in enzymes involved in sialic-acid catabolism^35–37^. This is consistent with the structure of EPS*_Lp_*. However, the present data cannot establish whether the loss of activity observed upon CBM removal is caused by a loss in stability, substrate affinity, or other effects. Interestingly, our co-modeled *Lvk1*GH123B-tetrasaccharide complex did not indicate direct interaction between the CBM and the EPS*_Lp_* sugar moieties. Instead, we found that R173 and K174 of the CBM32-like domain are positioned near the pyruvyl substituent, suggesting potential involvement in the recognition of the negatively charged carboxylate. This is consistent with previous studies showing the interaction of 4,6-pyruvylated mono- and oligosaccharides and GH and PL enzymes through positively charged amino acid side chains^38,39^. However, to our knowledge, there are no reports implicating the role of CBMs in 4,6-pyruvyl substituent recognition. The CBM32 domain in *Lvk1*GH123B could thus be involved in a previously unreported recognition of pyruvate carboxylate decorations within the polysaccharide backbone. Still, these proposed interactions are derived purely from predictions rather than experimentally determined structures and require future validation.

Glycan pyruvylations can be found across various phylogenetic orders of life, and their presence on residues within the backbone of polysaccharides has been reported in several bacterial EPS and capsular polysaccharides^11,40–42^. Few studies, however, have examined enzymatic cleavage at sites containing a pyruvylated backbone residue. Duckworth and Yaphe (1971) showed that agarase digestion of algal agar released a tetrasaccharide and a hexasaccharide, each containing an internal 4,6-*O*-pyruvylated galactose residue^43^. Further, xanthan lyases and pyruvylated-galactose-releasing β-galactosidases cleave linkages in which the pyruvylated residue occupies the enzymes -1/glycosyl-donor subsite and is released as the reaction product^44–46^. In contrast, *Lvk1*GH123B cleaves a β1→2-linked motif in which the pyvurylated residue occupies the +1 subsite. To our knowledge, this represents the first experimentally demonstrated example of enzymatic cleavage immediately upstream of a 4,6-pyruvylated sugar. Our previous data reported the exclusive detection of *Lvk1*GH123B in the EPS*_Lp_*_-_associated proteome as well as growth- and lysate-derived product profiles indicating the endo-type cleavage of a distinct linkage within the EPS*_Lp_* backbone. Together with activity observed here, this supports a physiological role of *Lvk1*GH123B in EPS*_Lp_* metabolism, plausibly as the first in a cascade of enzymes acting on EPS*_Lp_*, making it accessible for uptake and further degradation.

Overall, *Lvk1*GH123B expands the GH123 activity repertoire by establishing previously unreported endolytic activity towards a β1→2-linked, pyruvylated motif and linking it to an open active-site conformation. The findings connect this activity to an open substrate-binding cleft and the potential involvement of a CBM32 domain and illustrate how distant GH123 homologs can retain their apparatus for substrate-assisted catalysis while acquiring markedly different substrate specificities.

## Author Contributions

Conceptualization─G.V.–K., B.W. and V.D.K.; Methodology─V.D.K., H.K.H., P.M.M., G.J.B., Å.K.R., G.V.–K., and B.W.; Formal analysis─V.D.K., P.M.M., Å.K.R., H.K.H and G.J.B.; Data curation─V.D.K. and G.J.B.; Writing─original draft─V.D.K.; Writing─review and editing─V.D.K., P.M.M., G.J.B., H.K.H., Å.K.R., G.V.–K., and B.W.;─Visualization─V.D.K. and G.J.B.; Supervision─G.V.–K. and B.W.; Funding acquisition─G.V.–K. and B.W. This research did not involve human or animal participants.

## Funding Sources

This study was funded by the Research Council of Norway, grant number 326272. The computational work was performed on resources provided by Sigma2, the National Infrastructure for High Performance Computing and Data Storage in Norway, on the Olivia supercomputer through projects NN1003K and NS1003K.

## Declaration of use of generative artificial intelligence

During the preparation of this manuscript, the authors used Claude (Anthropic) and GPT-5.6 (OpenAI) to improve the clarity and language of selected passages and to assist with writing Python code. All AI-generated output was reviewed and verified by the authors, who take full responsibility for the final content.

## Acknowledgements

We are grateful to Bernard Henrissat and Nicolas Terrapon for their valuable guidance on CAZyme annotation and to Ahmad Tsjokajev for help with EPS_Lp_ production. The computational work was performed on resources provided by Sigma2, the National Infrastructure for High Performance Computing and Data Storage in Norway, on the Olivia supercomputer through projects NN1003K and NS1003K.

## Abbreviations

EPS: Exopolysaccharide
GH: Glycoside Hydrolase
SNFG: Symbol nomenclature for glycans

## Notes

### Competing Interest Statement

The authors have declared no competing interest.

