## Supplementary information for "Characterization of a glycoside hydrolase that cleaves the rare GalNAcβ1→2(4,6-*O*-pyruvyl)Gal motif within a bacterial exopolysaccharide"

*Corresponding author. Email: gustav.vaaje-kolstad@nmbu.no

### Supplementary Figures


Figure S1. Sequence logos of the region surrounding the *Lvk1*GH123B catalytic glutamate and auxiliary aspartate.

Figure S2. Model confidence of *Lvk1*GH123A and *Lvk1*GH123B

Figure S3. Comparison of select GH123 active sites.

Figure S4. SDS-PAGE of *Lvk1*GH123A and *Lvk1*GH123B.

Figure S5. $^1H$ NMR spectrum (400 MHz, D2O, 298 K) of $EPS_{LP}$ tetrasaccharide.

Figure S6. DEPTQ spectrum (100 MHz, $D_2O$, 298 K) of $EPS_{LP}$ tetrasaccharide.

Figure S7. Standard curves used for estimation of initial reaction rates in the pH assay

Figure S8. Fits for initial reaction rates of the pH dependence assay.

Figure S9. Standard curves used for estimation of initial reaction rates in the NaCl assay.

Figure S10. Fits for initial reaction rates of the NaCl assay.

Figure S11. Standard curves used for estimation of initial reaction rates in the substrate-saturation assay.

Figure S12. Fits for initial reaction rates of the substrate-saturation assay

Figure S13. Differential scanning fluorometric (DFS) assays of *Lvk1*GH123B and its variants.

Figure S14. Comparison of *Lvk1*GH123B WT and D589N reaction rates.

### Supplementary Tables

Table S1. Amino acid sequences of *Lvk1*GH123A, *Lvk1*GH123B, and *Lvk1*GH123B$_{\Delta CBM}$.

Table S2. Primers used for QuikChange mutagenesis.

Table S3. NMR data for EPS$_{LP}$ tetrasaccharide (400 MHz. 298 K).

### Supplementary Files

File S1.fasta. Amino acid sequences of all GH123 enzymes in the CAZy database.

File S2.fasta. Catalytic domains of *Lvk1*GH123A and *Lvk1*GH123B used for multiple sequence alignment.

File S3.tsv. Multiple sequence alignment of *Lvk1*GH123A with all amino acid sequences of all GH123 enzymes in the CAZy database.

File S4.tsv. Multiple sequence alignment of *Lvk1*GH123B with all amino acid sequences of all GH123 enzymes in the CAZy database.

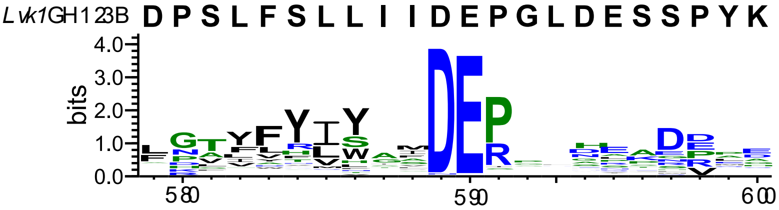


**Figure S1. Sequence logos of the region surrounding the *Lvk1*GH123B catalytic glutamate and auxiliary aspartate.** The dataset containing all GH123 amino acid sequences including *Lvk1*GH123B was clustered at 50% sequence identity using CD-HIT (version 4.8.1) retaining one representative per resulting cluster. Resulting sequences were aligned using MAFFT (version 7.526) and the region corresponding to D589 and E590 was identified using the aligned *Lvk1*GH123B sequence. Ten non-gap positions up- and downstream D589 and E590 were extracted, omitting columns representing insertions relative to Lvk1GH123B. The resulting alignment was visualized using WebLogo (version 3.9.1).

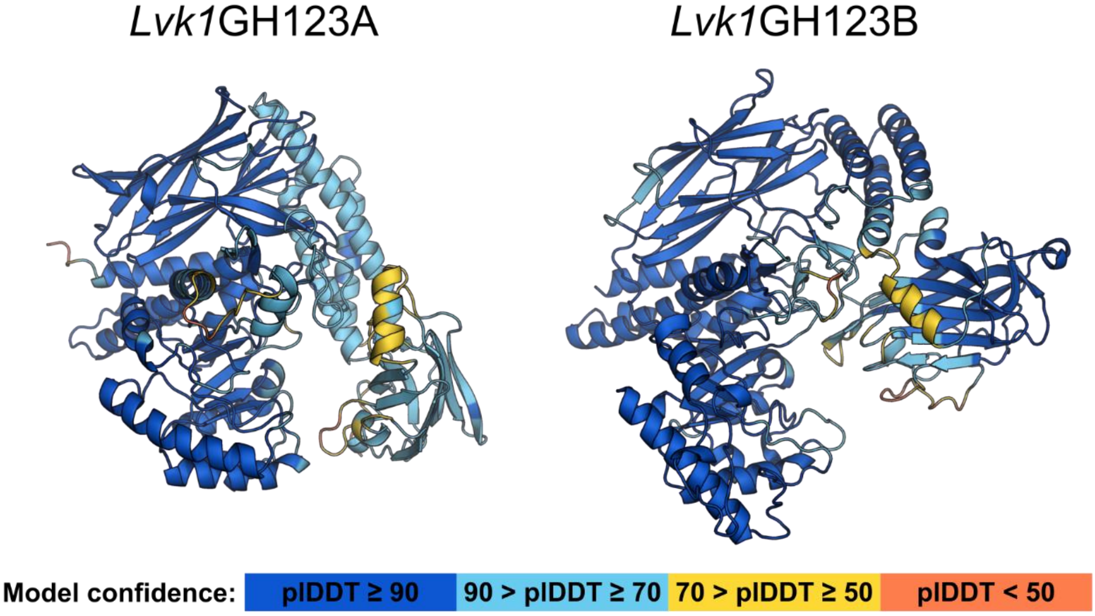


**Figure 2. Model confidence of *Lvk1*GH123A and *Lvk1*GH123B.** Structure models were obtained using the AlphaFold 3 server for single-chain predictions using default parameters and their amino acid sequence excluding signal peptides. Color indicates model confidence as follows: very high (pIDDT $\geq$ 90, blue), high (90 > pIDDT $\geq$ 70, light blue), medium (70 > pIDDT $\geq$ 50, yellow) and low (pIDDT < 50, orange).

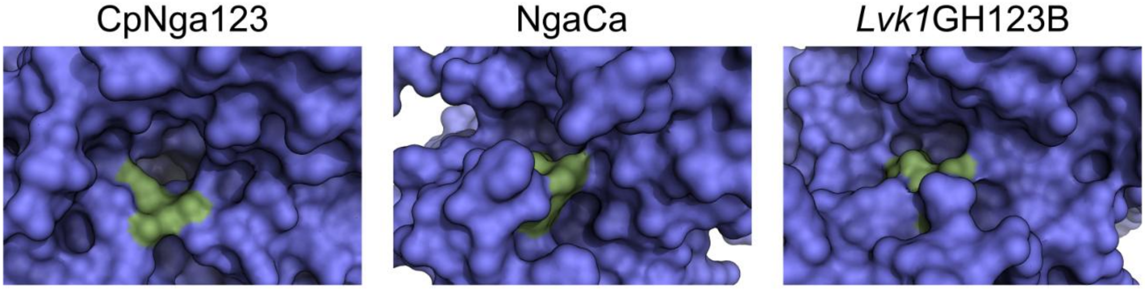


**Figure 3. Comparison of select GH123 active sites.** Illustrations show surface representations of CpNga123 (PDB: 5FQE) and NgaCa (PDB: 8K2F) and *Lvk1*GH123B. The predicted structure of *Lvk1*GH123B was obtained using its amino acid sequence and AlphaFold 3.

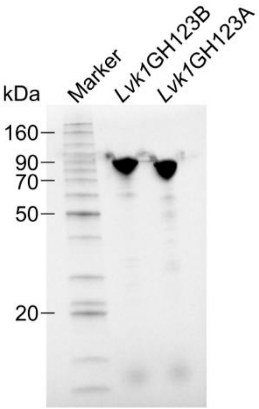


**Figure S4. SDS-PAGE of *Lvk1*GH123A and *Lvk1*GH123B.** Predicted masses of *Lvk1*GH123A and *Lvk1*GH123B are 88.25 kDa and 92.13 kDa, respectively.

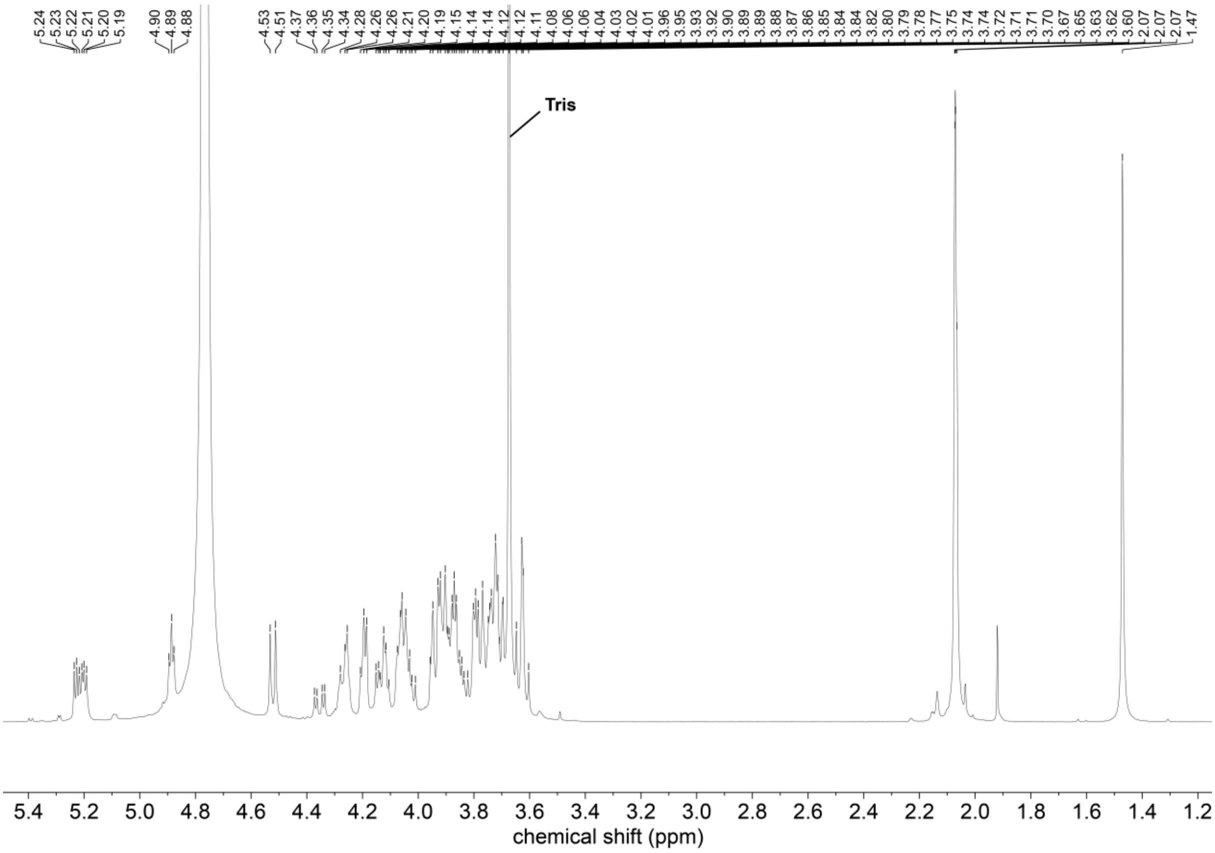


**Figure S5. $^1H$ NMR spectrum (400 MHz, $D_2O$, 298 K) of $EPS_{LP}$ tetrasaccharide.**

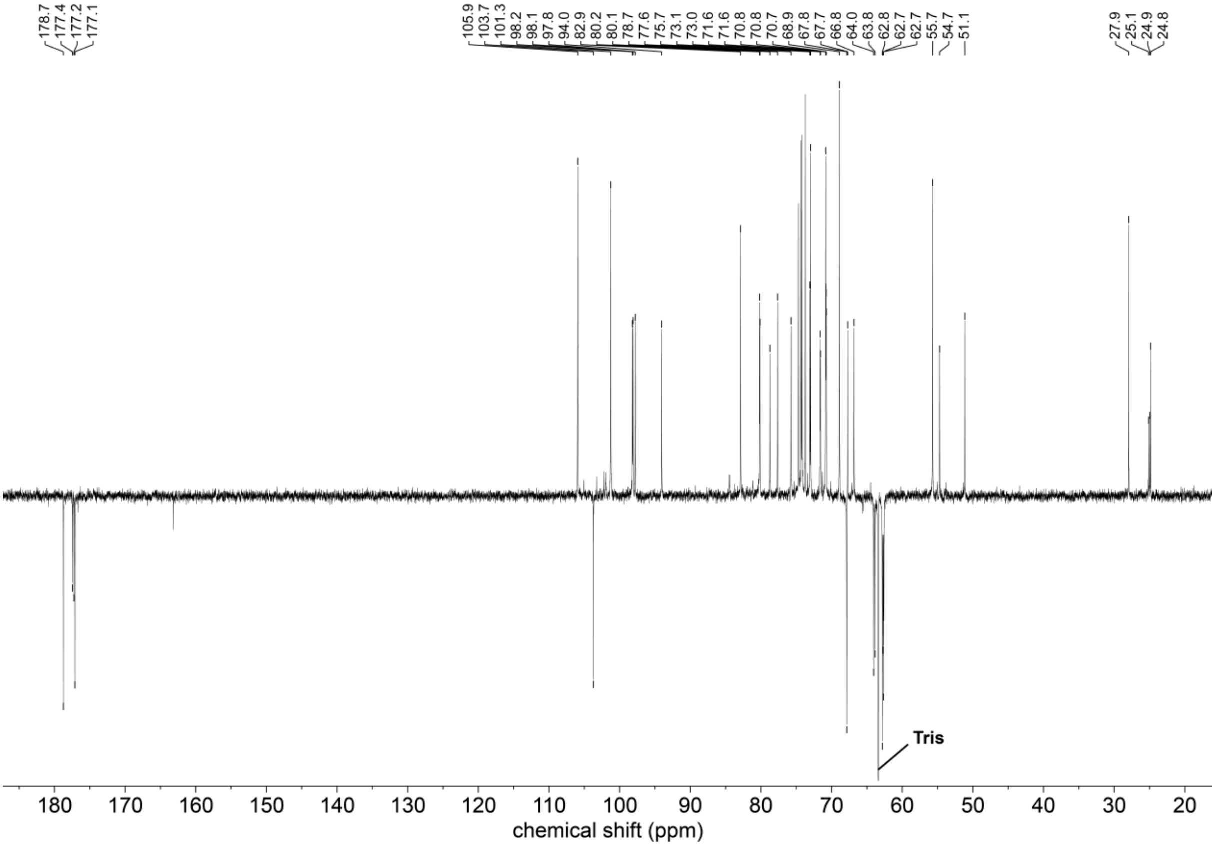


**Figure S6. DEPTQ spectrum (100 MHz, $D_2O$, 298 K) of $EPS_{LP}$ tetrasaccharide.**

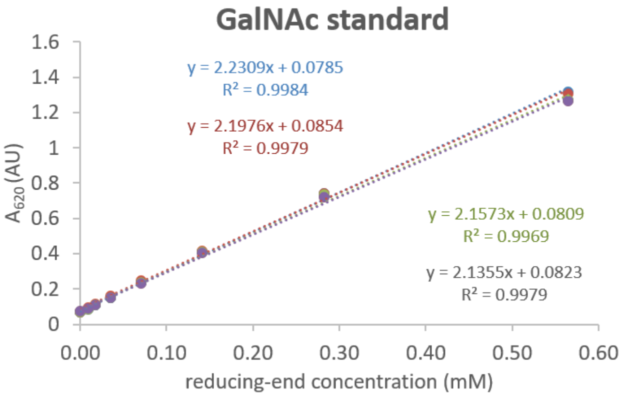


**Figure 7. Standard curves used for estimation of initial reaction rates in the pH assay.** Colors indicate independent replicates.

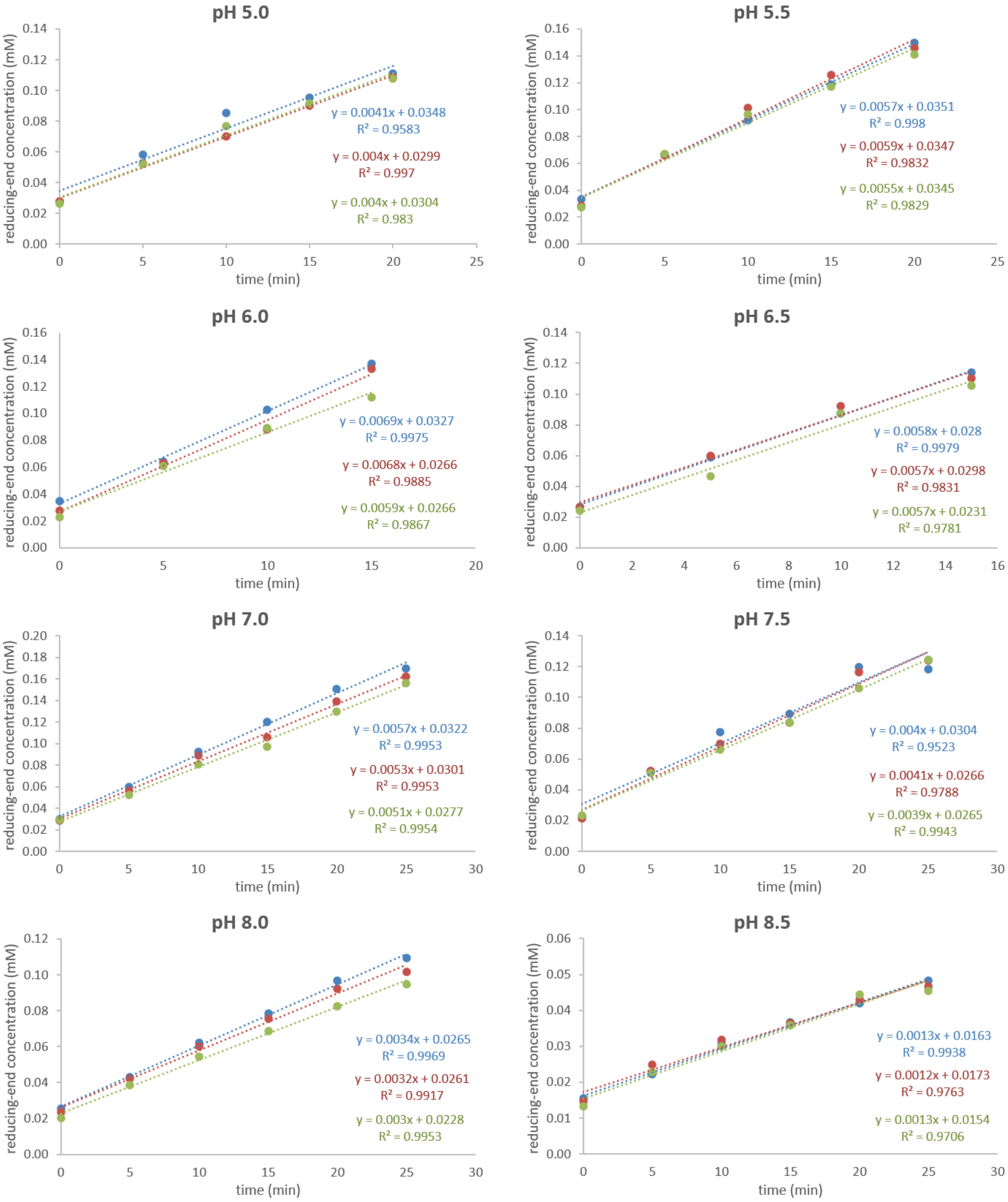


**Figure S8. Fits for initial reaction rates of the pH dependence assay.** Reactions were performed using 50 nM *Lvk1*GH123B with 3 mg/mL $EPS_{Lp}$ in 50 mM modified UB2 buffer (50 mM sodium acetate, 50 mM Bis-Tris, 50 mM Tris, 100 mM NaCl) adjusted to pH levels 5.0 to 8.5 using 37 % HCl. Colors indicate independent replicates.

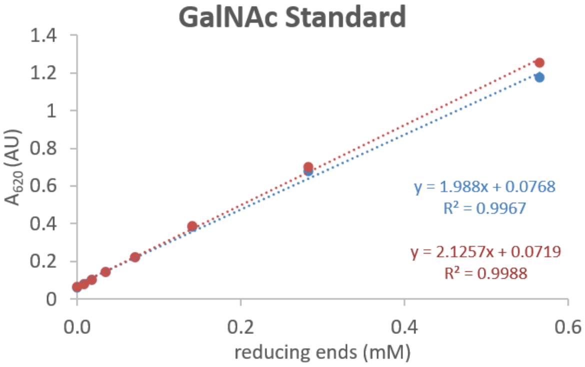


**Figure S9. Standard curves used for estimation of initial reaction rates in the NaCl assay.** Colors indicate independent replicates.

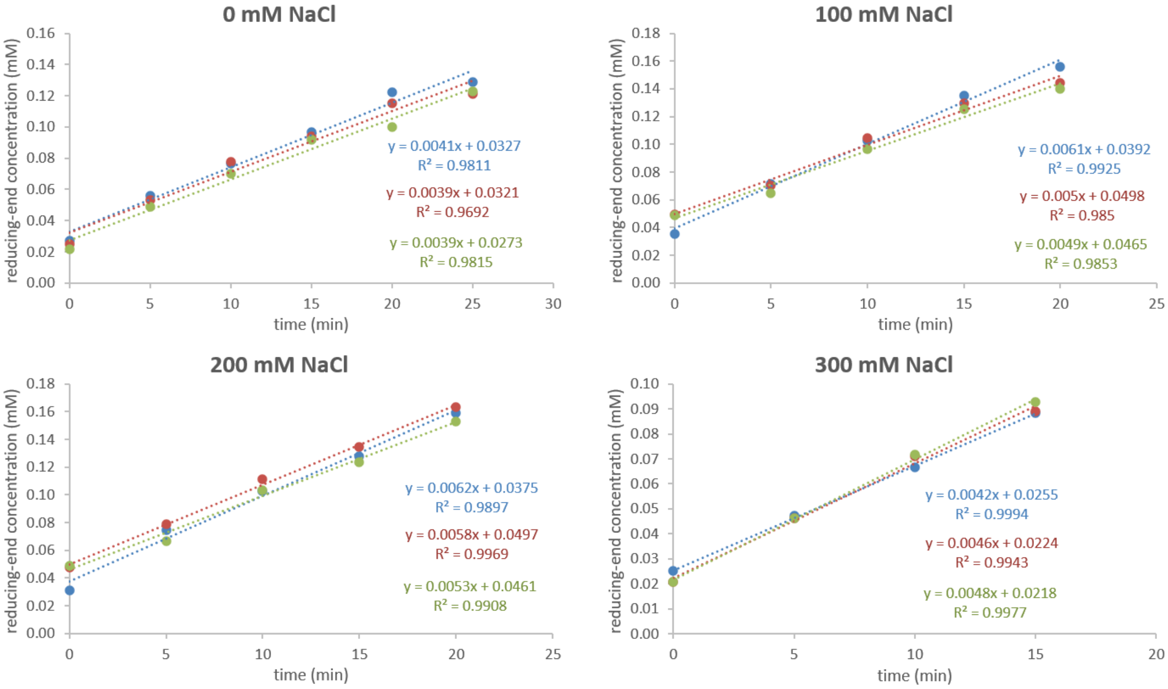


**Figure S10. Fits for initial reaction rates of the NaCl assay.** Reactions were performed using 50 nM *Lvk1*GH123B with 3 mg/mL $EPS_{Lp}$ in 50 mM Bis-Tris pH 6.0 and 0, 100, 200 or 300 mM NaCl. Colors indicate independent replicates.

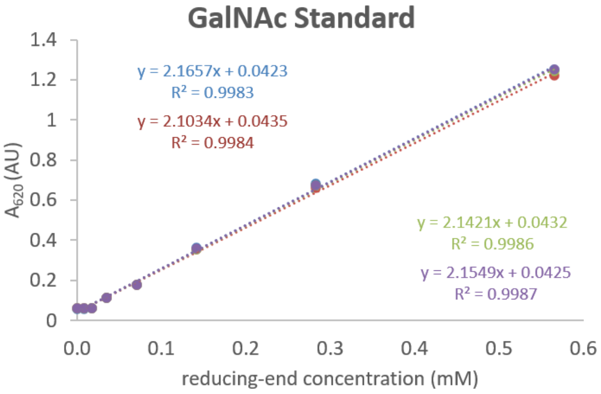


**Figure S11. Standard curves used for estimation of initial reaction rates in the substrate-saturation assay.** Colors indicate independent replicates.

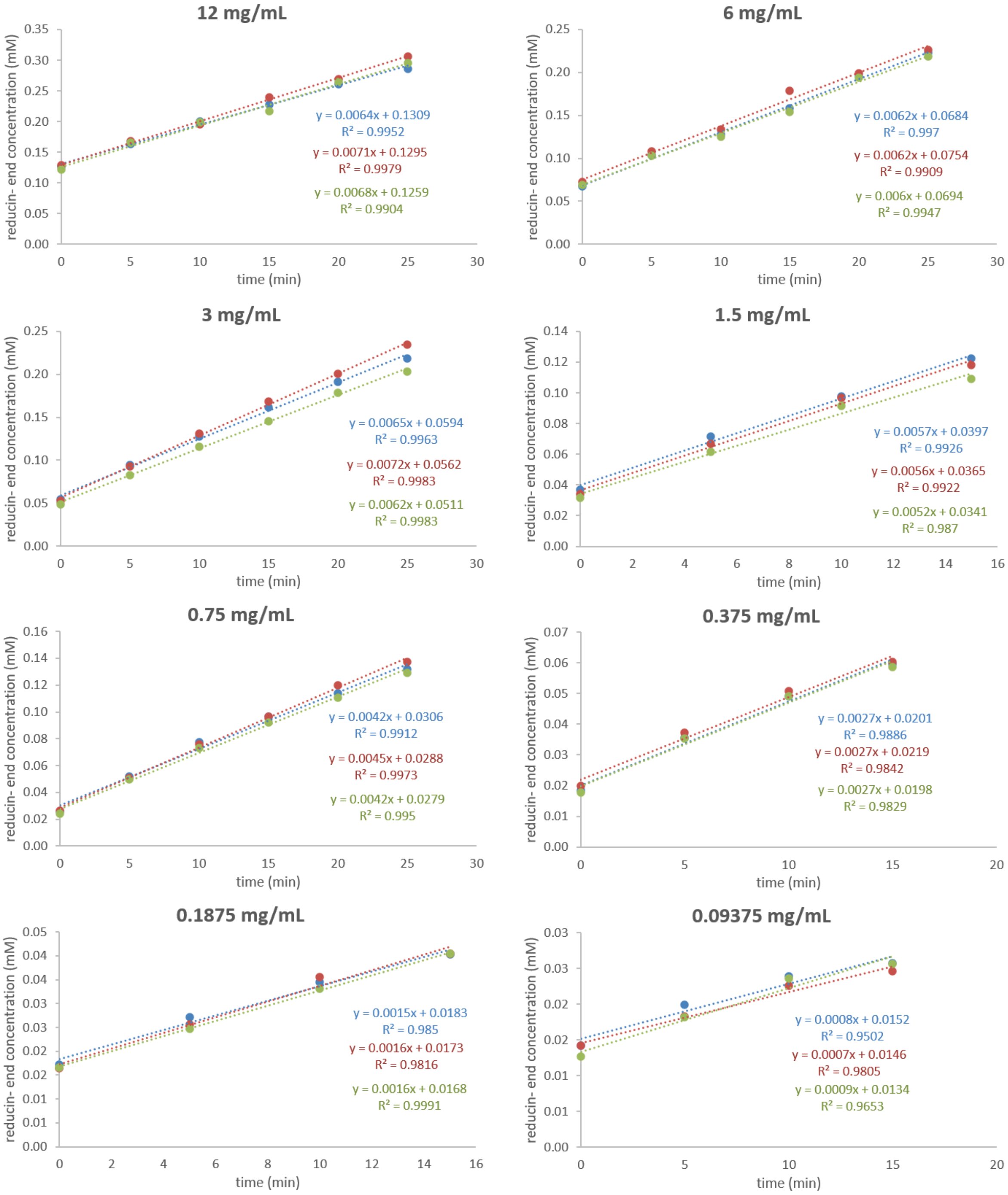


**Figure S12. Fits for initial reaction rates of the substrate-saturation assay.** Reactions were performed using 50 nM *Lvk1*GH123B in 50 mM Bis-Tris pH 6.0 and 200 mM NaCl, with $EPS_{Lp}$ concentrations of 12, 6, 3, 1.5, 0.75, 0.375, 0.1875 and 0.09375 mg/mL. Colors indicate independent replicates.

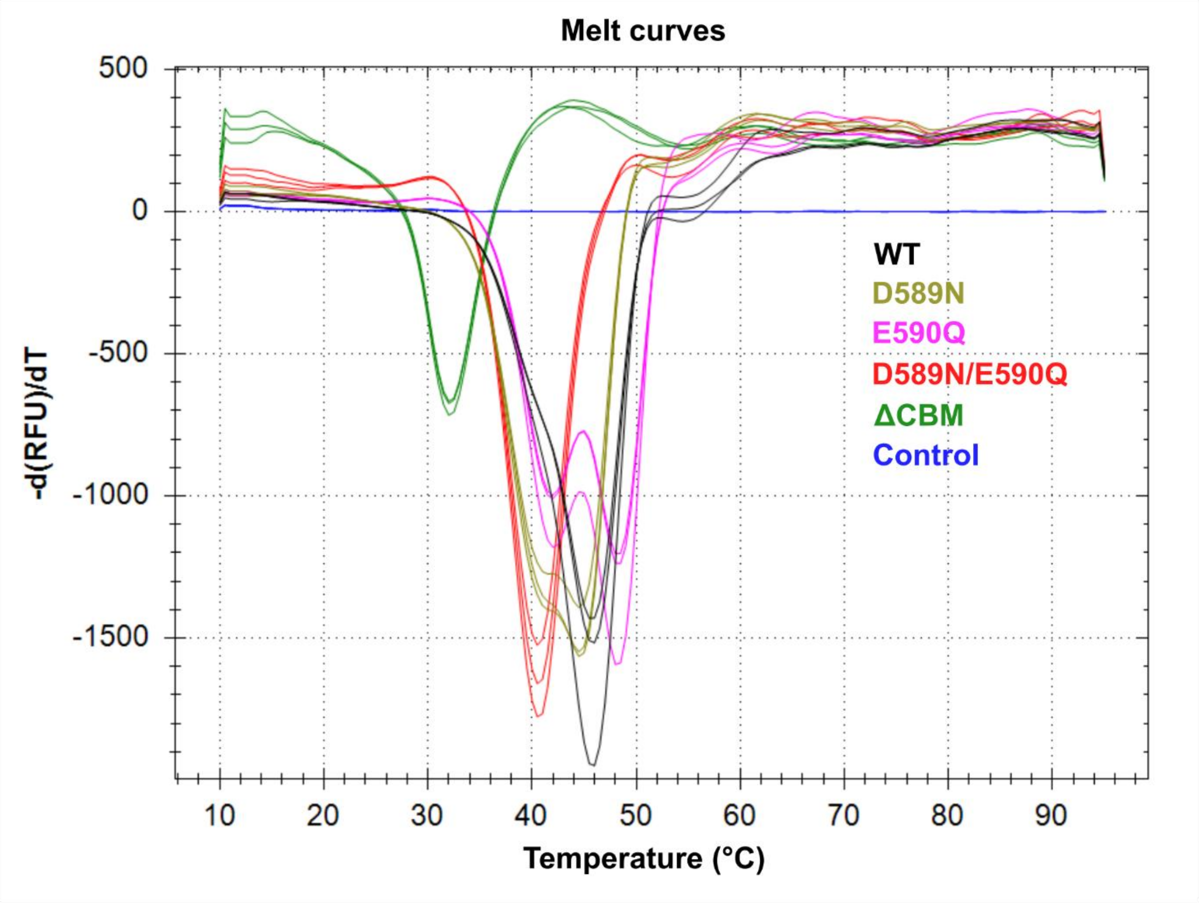


**Figure 13. Differential scanning fluorometric (DFS) assays of *Lvk1*GH123B and its variants.** Colored lines indicate independent replicates as follows: WT (black), D589N (yellow), E590Q (pink), D589N/E590Q (red), *Lvk1*GH123B$_{\Delta CBM}$ (green), control (blue).

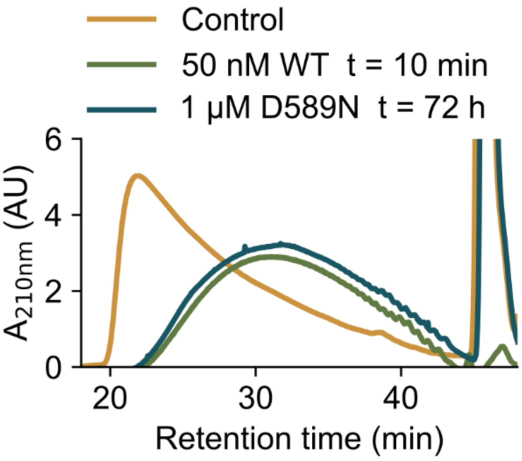


**Figure 14. Comparison of *Lvk1*GH123B WT and D589N reaction rates.** Reactions were performed using 3 mg/mL EPS$_{Lp}$ and 50 nM *Lvk1*GH123B (green), 1 μM D589N variant (blue), or no enzyme (yellow). The samples shown were collected after 10 min (WT) and 72 h (D589N, control), respectively.

**Table S1. Amino acid sequences of *Lvk1*GH123A, *Lvk1*GH123B, and *Lvk1*GH123B$_{\Delta CBM}$.** Sequences of *Lvk1*GH123A and *Lvk1*GH123B were obtained using the genes VK1_493 and VK1_2703, respectively. Sequence of *Lvk1*GH123B$_{\Delta CBM}$ was obtained using in-silico PCR using the *Lvk1*GH123B plasmid and ΔCBM primers listed in table S2. Sequences represent final polypeptides including the C-terminal $His_6$ tag for protein purification.

| Protein | Sequence |
| --- | --- |
| *Lvk1*GH123A | MGQPADRADTDWADMNQGATVVEETKGRSGDVWGLLGKDGGYRWIAPYPCSFVIDL<br>GQRREIRSLYFTGTNHGMWTPDQFTVEYLDGNSEWKILAKEDHWAGDAPIAYIKTLPV<br>AVTGSKIRFRAEKGGLHKDISAEHKAYVTKTRGNHLLLTHFSVYPGTRVPALVEQIRDE<br>LEIAWAKGSIISAQRERIPPGMTERFDGIMEQLRTIRGILSDGQPLTEHHRDLLALKVKLD<br>EIHRETILSRNQKLREELRSGHLAGIAPPLERIRQDLFTGPVNHRSETWSARREAEDLQIA<br>FHSGGKAFGNLRLEAGPLHGEGGRTIPSAAIQLYRGVYVNTQQPHYPVDHVGRHFDGL<br>VPLDAASPPVRAEPDTTTIFWATILTPENQPAGKYEGSLKLYDGDVLLWEFQLIHHVWN<br>FTLPLTSGLKNIFGISGPMWKGYYGKGWSGPGSTTKGYKEFAELWLQYRLSPTNLYIDS<br>PQPALENASTYVDKGLNTINLGRATGPNRDEEWFKGFLVKLKEYDHRVKALGLQDKV<br>FIYLTDEPFPKDYPDLINRAKRIKEVTDLPLYAAFHKFESDFPEELADLIDIWGPTFNVYE<br>KHREWFQERRRKGDQVWWYFVGWGINIDQSPLRARAFPWMTWNENLEGIMQWAAN<br>RYWHKGQVIDNWDARSFLTHNGLANYVYPGPDGSVYPSARLSHMRDGMEDYEYLGL<br>LRTLLDHEEKSSAPDGEFIRRARAALDLKSLIPTPGSINEVPLLWTERRNEIGNLIHLKSSP<br>AADLEHHHHHH |
| *Lvk1*GH123B | MGAENIALGRPYTAYPRLGGHPSTNNGKEATKLTDGLRSGKVLWEDPEHTVGWVDAR<br>WPVQIVVDLGERKPISGISLGCGAGVALSSKNIYIWPGTIDLYVSDDAKEWHRIAELTSL<br>NDLDNEVLPPLGGGYAYRRIASDRLRAAGRYVRVVLSVRKEVFLDEIEIHRGDDSLLS<br>WKPSKPGITGDKIEKEIVRTDATLFVSKRRHRMDIAAIMAQLASLPEEKAAPIRTRLTSL<br>RKTAQEMNDNPPDKRAILPQGDIGRAILAEQAAVWRAGGIQPLTVWQSPAGTDPRWLE<br>TPPAEADPRLSVHLIRGEDRTATFNITNASPQQQQLTLSITGHGDASHIQVRSVEWTETV<br>ARTAITHALPAAEKVAEGHRITIPSGMTRQVSLSIHGAGKTGGSTGSIKLTAADAAIPVR<br>EIPFTVHLHPFDFPAKQALHFSGWDYLNKWDLTRYGVTPATMRPFRDLVRDYKLDLP<br>WGPITVWPKGKFSKDQTYASTADQPDTTMFDTWVKDIMPGGHNYRINISGRTKDNRA<br>RIDGIYHDTDPEAFDKRVATWLRFWEKHVISQGMDPSLFSLLIIDEPGLDESSPYKEDQA<br>IRVWIEAVKKSGVRFRMWMDPVYHEPWNAYQPSIDAMDQLCLKYSHLVTHGKRYVD<br>YYKNRSPRQQLNLYECYPIVDGFDPYSYWRLQAWMAWTMDADAIGFWCVADTGRAS<br>SFGSWNNGLNSLHYCPLFLDAKEVVPGKAIEAIREGIYDFQYLVLLRDAIKAARGKGVD<br>AGKIEAAEKLLAEAPQEVLWNHGALAEPKWLATTRIDRTIADQMRLRILDSLASLEHH<br>HHHH |
| *Lvk1*GH123B$_{\Delta CBM}$ | MDATLFVSKRRHRMDIAAIMAQLASLPEEKAAPIRTRLTSLRKTAQEMNDNPPDKRAIL<br>PQGDIGRAILAEQAAVWRAGGIQPLTVWQSPAGTDPRWLETPPAEADPRLSVHLIRGED<br>RTATFNITNASPQQQQLTLSITGHGDASHIQVRSVEWTETVARTAITHALPAAEKVAEG<br>HRITIPSGMTRQVSLSIHGAGKTGGSTGSIKLTAADAAIPVREIPFTVHLHPFDFPAKQAL<br>HFSGWDYLNKWDLTRYGVTPATMRPFRDLVRDYKLDLPWGPITVWPKGKFSKDQTY<br>ASTADQPDTTMFDTWVKDIMPGGHNYRINISGRTKDNRARIDGIYHDTDPEAFDKRVA<br>TWLRFWEKHVISQGMDPSLFSLLIIDEPGLDESSPYKEDQAIRVWIEAVKKSGVRFRMW<br>MDPVYHEPWNAYQPSIDAMDQLCLKYSHLVTHGKRYVDYYKNRSPRQQLNLYECYPI<br>VDGFDPYSYWRLQAWMAWTMDADAIGFWCVADTGRASSFGSWNNGLNSLHYCPLFL<br>DAKEVVPGKAIEAIREGIYDFQYLVLLRDAIKAARGKGVDAGKIEAAEKLLAEAPQEVL<br>WNHGALAEPKWLATTRIDRTIADQMRLRILDSLASLELEHHHHHH |

**Table S2. Primers used for QuikChange mutagenesis.**

| Primer | Sequence |
| --- | --- |
| D589N_f | ggcccggttcgttgataatgagcagggaga |
| D589N_r | tctccctgctcattatcaacgaaccgggcc |
| E590Q_f | tcgtccaggcccggctggtcgataatgagcag |
| E590Q_r | ctgctcattatcgaccagccgggcctggacga |
| D589N/E590Q_f | cgtccaggcccggctggttgataatgagcagggagaac |
| D589N/E590Q_r | gttctccctgctcattatcaaccagccgggcctggacg |
| ΔCBM_f | taccatggacgcgacgctgtttgtttc |
| ΔCBM_r | tcgcgtccatggtatatctccttcttaaagt |

**Table S3. NMR data for $EPS_{Lp}$ tetrasaccharide (400 MHz. 298 K).** Chemical shifts (δ) are reported in ppm and coupling constants (J) given in Hz.

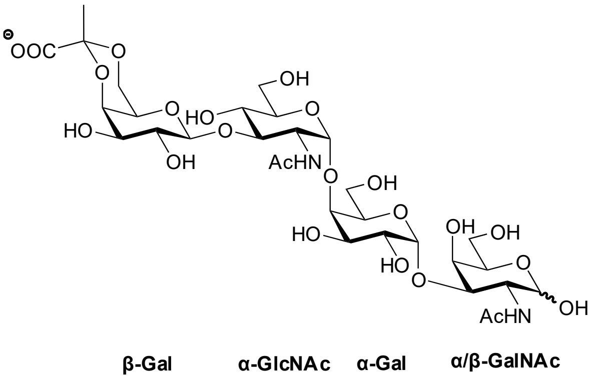


| | | β-Gal | α-GlcNAc | α-Gal | α-GalNAc | β-GalNAc |
|---|---|---|---|---|---|---|
| 1 | $\delta$ H<br>$^3J_{H-H}$<br>$\delta$ C | 4.52<br>7.8<br>105.9 | 4.88/4.89<br>3.5<br>101.3 | 5.20/5.21<br>4.0<br>98.1/98.2 | 5.23<br>3.8<br>94.0 | 4.76<br>8.3<br>97.8 |
| 2 | $\delta$ H<br>$\delta$ C | 3.63<br>73.0 | 4.13<br>55.7 | 3.94<br>70.7/70.8 | 4.35<br>51.1 | 4.03<br>54.7 |
| 3 | $\delta$ H<br>$\delta$ C | 3.73<br>74.2 | 3.91<br>82.9 | 3.86<br>71.5/71.6 | 4.05<br>75.7 | 3.85<br>78.7 |
| 4 | $\delta$ H<br>$\delta$ C | 4.20<br>73.7 | 3.70<br>70.8 | 4.06<br>80.1/80.2 | 4.27<br>67.7 | 4.20<br>66.8 |
| 5 | $\delta$ H<br>$\delta$ C | 3.63<br>68.9 | 4.27<br>74.3 | 3.71<br>77.6 | 4.12<br>73.1 | 3.70<br>70.8 |
| 6 | $\delta$ $H^1$<br>$\delta$ $H^2$<br>$\delta$ C | 3.94<br>4.05<br>67.8 | 3.87<br>3.77<br>62.8 | 3.73<br>3.73<br>62.7 | 3.77<br>3.77<br>64.0 | 3.80<br>3.80<br>63.8 |
| HNAc | $\delta$ $C\underline{H_3}$<br>$\delta$ $\underline{C}H_3$<br>$\delta$ CO | - | 2.07<br>24.8<br>177.1 | - | 2.07<br>24.9<br>177.2 | 2.07<br>25.1<br>177.4 |
| Pyr | $\delta$ H<br>$\delta$ $\underline{C}H_3$<br>$\delta$ $O\underline{C}O$<br>$\delta$ CO | 1.47<br>27.9<br>103.7<br>178.7 | - | - | - | - |
